# Host sensing of microbial nutrient consumption couples epithelial differentiation to type 2 immunity

**DOI:** 10.64898/2026.12.02.770566

**Authors:** Hongyu Wu, Rassem Fattah, Pianpian Lin, Victoria Skovorodnev, P. Juliana Perez-Chaparro, Ejae Bewaji, Erika L. Pearce, Stephen H. Leppla, Eric V. Dang

## Abstract

Host responses to microbes at mucosal surfaces are commonly understood through ligand recognition or damage sensing paradigms^1–4^. Whether mammalian hosts can also detect microbial nutrient consumption, in which microbial enzymatic activity alters the local metabolic environment, remains poorly understood. Here, we show that intestinal colonization by the allergy-associated commensal fungus *Wallemia mellicola* induces tuft cell expansion in the colon independently of canonical STAT6-dependent type 2 cytokine signaling. <u>Using</u> <u>biochemical purification coupled with intestinal organoid bioassays, we identified a secreted</u> <u>dual-substrate L-asparaginase that was sufficient to increase tuft cell abundance. *W. mellicola*</u> <u>supernatant depleted glutamine and asparagine from organoid medium, and colonization was</u> <u>associated with reduced fecal pools of both amino acids.</u> <u>Combined glutamine/asparagine</u> <u>limitation reduced epithelial proliferative activity and increased tuft cell and other secretory lineage programs. *In vivo*, amino acid supplementation attenuated the *W. mellicola* associated</u> <u>colonic tuft cell–IL-25 response and airway eosinophilia, whereas dietary asparagine withdrawal</u> <u>increased tuft cell abundance and was associated with a modest increase in airway eosinophilia</u> <u>under glutamine limited conditions. These findings support microbial glutamine and asparagine</u> <u>depletion as a route by which fungal metabolic activity can remodel the intestinal epithelium and</u> <u>shape distal type 2 immunity</u>.

## Main

Epithelial tissues must interpret diverse microbial signals at mucosal surfaces to maintain tissue homeostasis and barrier defense^1,5^. Current models of host-microbe communication are largely organized around two classes of inputs: the detection of defined microbial ligands and the sensing of tissue damage^2,3,6–17^. These paradigms have established how epithelial cells detect microbial metabolites, such as short-chain fatty acids or succinate, through receptor-mediated chemosensory pathways^6–9,18^. In parallel, epithelial cells release IL-33 in response to tissue damage driven by microbe-derived proteases or pore-forming toxins^10,19^. However, microbial growth also reshapes the local chemical landscape through nutrient consumption, altering metabolite availability without necessarily generating active signaling molecules^20^. Whether epithelial cells can interpret microbe-driven changes in resource availability as instructive <u>signals that alter epithelial composition or immune programming</u> <u>remains poorly understood</u>.

Tuft cells are a rare chemosensory epithelial lineage found in numerous mucosal tissues, particularly the intestine, where they have emerged as key regulators of type 2 immune responses^21–25^. Tuft cells express components of the canonical taste receptor transduction pathway, including gustducin and TRPM5, enabling detection of luminal metabolites such as succinate and other microbe-derived cues^8,9,24,26,27^. In the small intestine, activation of this pathway induces tuft cell IL-25 release, leading to ILC2 activation and subsequent STAT6-dependent amplification of tuft cell differentiation from LGR5^+^ crypt stem cells^8,23,28,29^. This feed-forward circuit has been well-characterized during helminth and protist exposure and provides a paradigm for how epithelial sensing of microbial metabolites is coupled to immune-mediated tissue remodeling^30,31^.

The current model of tuft cell regulation in the small intestine has two defining features. First, activation is initiated by ligand-based sensing of microbial products. Second, sustained tuft cell expansion depends on type 2 cytokine feedback. Whether tuft cells can also be induced by changes in the local metabolic environment, such as nutrient depletion resulting from microbial enzymatic activity, has not been examined. Notably, tuft cell expansion in the colon remains poorly understood, with few known activating stimuli and unclear requirements for canonical gustducin-TRPM5 signaling or STAT6-dependent differentiation^9,32,33^. This raises the possibility that distinct epithelial sensing mechanisms operate in this compartment.

Fungi represent a compelling context in which to examine whether epithelial tissues can sense microbial nutrient consumption. As components of the intestinal microbiota, fungi secrete a diverse array of extracellular enzymes to acquire nutrients from their environment, which have the potential to directly reshape the metabolic landscape of colonized tissues^34–36^. Experimental models of intestinal fungal colonization have shown that fungal dysbiosis in the gut is sufficient to potentiate type 2 immune responses at distal mucosal sites, yet the signals that initiate this response remain largely undefined^37–41^. Notably, many allergenic molds secrete amino acid-metabolizing enzymes, raising the possibility that epithelial cells may not only respond to specific fungal ligands, but to the metabolic consequences of fungal colonization or growth^42^.

Among intestinal fungi associated with allergic sensitization, *Wallemia mellicola* has emerged as a tractable model organism. This basidiomycete is enriched following antifungal perturbation of the gut mycobiota and is sufficient, upon intestinal colonization, to amplify allergic airway inflammation in mice^37–39,43,44^. Despite this well-established phenotype, it remains unknown how *W. mellicola* is sensed by the intestinal epithelium and whether its effects are mediated through epithelial damage, immune recognition of fungal components, or alternative sensing mechanisms, although these are not necessarily mutually exclusive. These features make *W. mellicola* an ideal system to interrogate whether epithelial cells, and tuft cells in particular, can detect fungal metabolic activity. Here, we show that *W. mellicola* expands colonic tuft cells independently of STAT6 and that a secreted fungal asparaginase is sufficient to drive tuft cell expansion in organoids, pointing to a mechanism by which epithelial tissues respond to microbial nutrient depletion, thereby linking environmental resource availability to <u>epithelial</u> <u>remodeling</u>.

### *Wallemia mellicola* colonization expands colonic tuft cells

An altered gastrointestinal mycobiota, including expansion of the fungus *Wallemia mellicola*, is associated with exacerbated allergic airway disease and enhanced airway eosinophilia following allergen challenge^37,38,43^. <u>To investigate the intestinal response to *W. mellicola*, we</u> used a colonization protocol adapted from published work^38^, involving 7 days cefoperazone <u>pretreatment followed by a single oral fungal gavage and antibiotic withdrawal (</u>**Fig. 1a**). <u>Because cefoperazone could independently affect the intestinal mycobiota, we characterized</u> <u>the effect on the resident fungal community with fecal shotgun metagenomic sequencing by</u> <u>comparing untreated mice with mice that had received 7 days of cefoperazone followed by a 7</u> <u>day recovery period, matching the timing of our intestinal phenotypic readout. Fecal shotgun metagenomic sequencing showed reduced class-level Shannon diversity (</u>**Extended Data Fig. 1a**<u>) and an increased relative proportion of fungal reads (</u>**Extended Data Fig. 1b**<u>) relative to</u> <u>untreated mice. Critically, mass-normalized pan-fungal qPCR showed no significant change in relative abundance of fecal fungal DNA (</u>**Extended Data Fig. 1c**<u>), and overall community</u> <u>structure did not differ significantly between groups (Bray–Curtis PERMANOVA P = 0.0714;</u> **Extended Data Fig. 1d**<u>), indicating that the antibiotic treatment depletes bacterial communities</u> <u>without provoking expansion of the total fungal load</u>.

**Figure 1.**
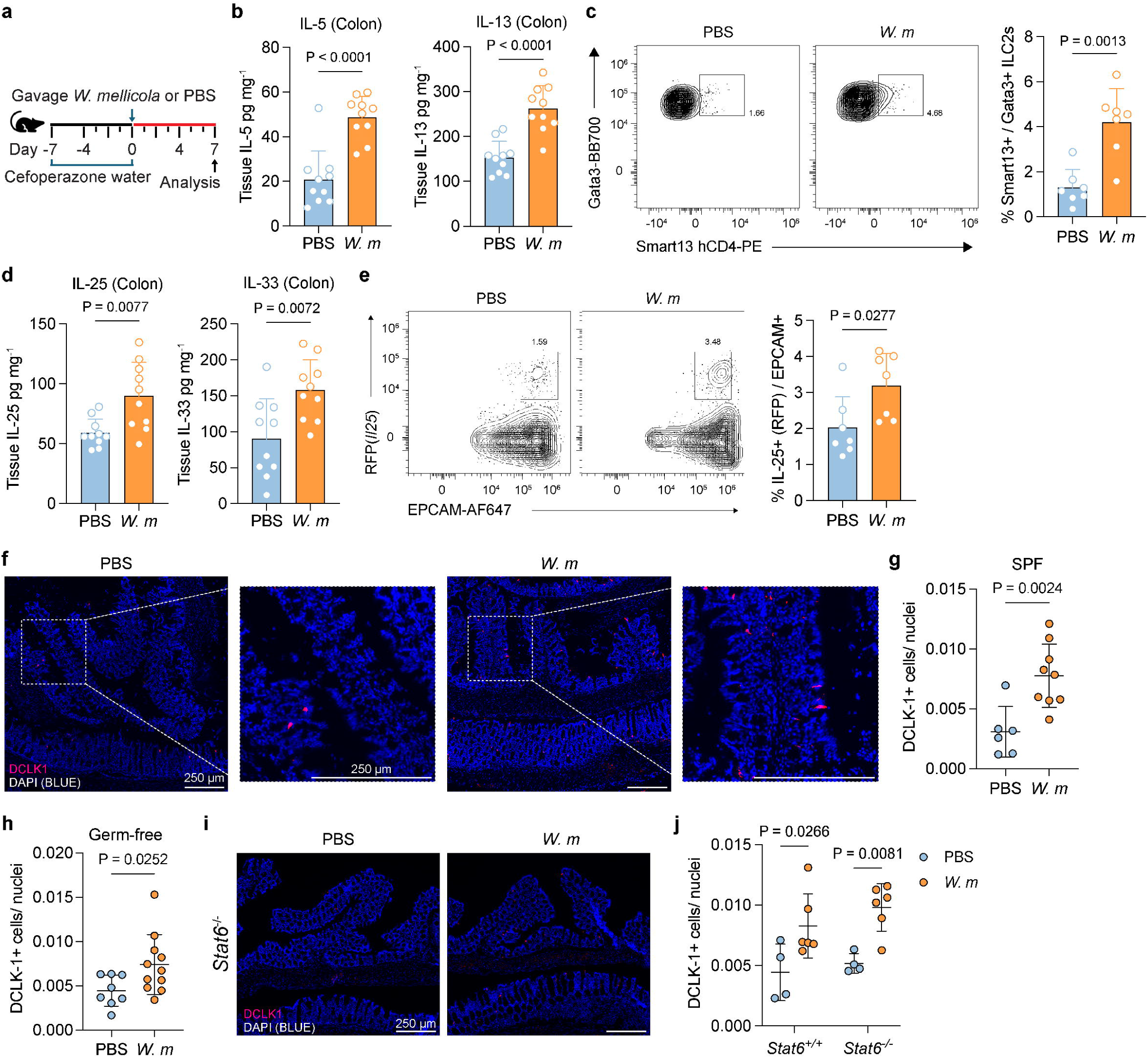
*Wallemia mellicola* colonization expands colonic tuft cells independently of STAT6 **a,** Schematic of the experimental design. Specific-pathogen-free (SPF) mice received cefoperazone (0.5 mg/ml) in drinking water for 7 days, followed by a single oral gavage of PBS or *W. mellicola* (*W. m*) conidia on day 0. Water was replaced with regular drinking water, and mice were analyzed on day 7. **b,** ELISA of IL-5 and IL-13 protein in proximal-mid colon from SPF mice treated with PBS or colonized with *W. mellicola* (*W. m*) (*n=10*). **c,** Representative flow cytometry plots and percentage of Smart13⁺ cells among Gata3⁺ ILC2s in the proximal-mid colonic lamina propria from mice treated as indicated (*n=7*). **d,** ELISA quantification of IL-25 and IL-33 in proximal-mid colon from mice treated as indicated (*n=10*). **e,** Representative flow cytometry plots and percentage of IL-25 reporter (RFP⁺) expression among EpCAM⁺ epithelial cells in proximal-mid colon from indicated treatment groups (*n=7*). **f-h,** Representative images (**f**) and DCLK1^+^ tuft cells quantification (**g,h**) of proximal-mid colon sections from SPF mice (**g**, PBS, *n*=6; *W. m*, *n*=9) and germ-free mice (**h**, PBS, *n*=8; *W. m*, *n*=11). SPF mice were treated as shown in **a**. Germ-free mice received two oral gavages of 5 × 10^6^ *W. mellico*la conidia per gavage without antibiotic pretreatment and were analyzed 7 days after the second gavage. **i,j,** Representative images (**i**, *Stat6*^−/-^ mice) and DCLK1^+^ tuft cells quantification (**j**) of proximal-mid colon sections from *Stat6*^+/+^ mice (**j**,left, PBS, *n*=4; *W. m*, *n*=6) and *Stat6*^−/-^ mice (**j**,right, PBS, *n*=4; *W. m*, *n*=6) treated as shown in **a**. Data are mean ± s.d. two-sided Welch’s t-test (**b,c,d,e,g,h**); two-way ANOVA with Šídák’s test (**j**). Scale bars, 250 µm.

To define the initiating intestinal response to *W. mellicola*, we first measured type 2 cytokine production in intestinal tissues following colonization. Enzyme-linked immunosorbent assays (ELISA) revealed elevated IL-5 and IL-13 specifically in the colon, with no changes in the small intestine (**Fig. 1b and Extended Data Fig. 2a**). This regional specificity is consistent with the preferential colonization of the large intestine by *W. mellicola*^38^. To examine the contribution of major type 2 cytokine-producing populations to the elevated colonic IL-13, we analyzed IL-13 reporter (Smart13) mice^45^. We observed an increase in the proportion of IL-13^+^ (Smart13^+^) type 2 innate lymphoid cells (ILC2s) following *W. mellicola* colonization, whereas the proportion of IL-13⁺ Th2 cells remained comparable to controls (**Fig. 1c and Extended Data Fig. 2b**). Given the increase in IL-13-producing ILC2s, we next assessed induction of the alarmin cytokines IL-25 and IL-33, which are known to activate ILC2s^46–49^. <u>Both IL-25 and IL-33 protein levels were significantly increased in the colon following *W. mellicola* colonization (</u>**Fig. 1d**<u>), indicating that the response is not restricted to a single alarmin pathway. Whereas IL-33 is expressed across</u> diverse stromal, endothelial, and epithelial compartments in the gut^50^, tuft cell is the dominant source of epithelial IL-25^23^. Using IL-25 reporter (Flare25) mice^23^, we observed an increased frequency of IL-25⁺ EpCAM⁺ epithelial cells in the colon by flow cytometry. However, the frequency of IL-25⁺ EpCAM⁺ epithelial cells was not altered in the small intestine (**Fig. 1e and** Extended Data Fig. 2c).

Because tuft cells represent the dominant epithelial source of IL-25 in the intestine ^23^, we next tested whether this increase reflected an expansion of the tuft cell lineage. To address this, we quantified the frequency of tuft cells by immunofluorescence staining for the tuft cell marker doublecortin-like kinase 1 (DCLK1). Consistent with the colon-restricted induction of type 2 cytokines and alarmins, tuft cell abundance in the small intestine remained unchanged (**Extended Data Fig. 2d,e**). In contrast, DCLK1⁺ tuft cells were significantly expanded in the colon following *W. mellicola* colonization (**Fig. 1f,g**<u>). To determine whether this effect required live fungi, we administered heat-killed *W. mellicola*. Unlike live *W. mellicola*, the heat-killed</u> <u>preparation did not increase colonic tuft cell abundance relative to PBS controls (</u>**Extended Data Fig. 2f**<u>), indicating the effect depends on live fungus or on a heat-labile component.</u>

We next asked whether increased colonic tuft cell abundance was a general consequence of intestinal fungal colonization. To address this, we tested *Candida albicans*, a common intestinal commensal that has also been shown to exacerbate allergic airway inflammation^41,51^. *C. albicans* colonization did not induce colonic tuft cell expansion (**Extended Data Fig. 2g**). Thus, the response was not shared by these two allergy-associated fungal colonizers. Furthermore, mono-association of germ-free mice with *W. mellicola* similarly induced colonic tuft cell expansion (**Fig. 1h and Extended Data Fig. 2h**), suggesting this effect is independent of antibiotic conditioning or interactions with the existing microbiota. This colon-specific tuft cell expansion was surprising, because unlike the established STAT6-dependent feed-forward circuit described in the small intestine, colonic tuft cells are not thought to expand in response to type 2 cytokine signaling *in vivo*, and in general there are few described examples of tuft cell expansion in the large intestine^9,32,52^.

To functionally test whether colonic tuft cell expansion required canonical STAT6-mediated type 2 signaling, we colonized *Stat6^−/-^* mice with *W. mellicola*. Intriguingly, colonic DCLK1⁺ tuft cell numbers remained significantly elevated in STAT6-deficient mice, comparable to wild-type controls (**Fig. 1i,j**). Thus, tuft cell expansion following *W. mellicola* colonization proceeds independently of STAT6-mediated feedback signaling, suggesting the existence of a non-canonical epithelial remodeling pathway initiated by luminal fungal cues.

### A secreted *W. mellicola* protein drives tuft cell expansion

Given that *W. mellicola* drives tuft cell expansion independent of STAT6 signaling *in vivo*, we hypothesized that the fungus provides cues that act directly on the epithelium to promote tuft cell expansion. To test this, we employed an intestinal organoid bioassay to isolate epithelial-intrinsic responses in the absence of immune cells or neurons (**Fig. 2a**). Treatment of organoids derived from small intestinal crypts with cell-free *W. mellicola* culture supernatant significantly increased the abundance of DCLK1⁺ tuft cells compared with medium controls. This effect mimics the expansion observed *in vivo*, albeit to a lesser extent than IL-13 positive control (**Fig. 2b,c**). <u>Consistent with the imaging-based increase in tuft cell area fraction, RT-qPCR analysis</u> <u>also confirmed significant upregulation of the tuft cell marker *Dclk1* in *W. mellicola* supernatant treated organoids (</u>**Extended Data Fig. 3a**). Organoids treated with *W. mellicola* supernatant are associated with crypt atrophy, suggesting that this activity broadly influences epithelial growth dynamics (**Extended Data Fig. 3b**). Colonic organoids were also examined and showed a similar increase in tuft cell staining following *W. mellicola* supernatant treatment (**Extended Data Fig. 3c**). Notably, IL-4 also increased tuft cell area in colonic organoids (**Extended Data Fig. 3c**), indicating that colonic epithelium retains competence to respond to IL-4 *in vitro* despite its relative refractoriness *in vivo*^9^. <u>Unlike *W. mellicola* supernatant, treatment with *C. albicans* supernatant did not increase tuft cell area in the organoid culture (</u>**Extended Data Fig. 3d**), <u>which is consistent with the absence of colonic tuft cell expansion following *C. albicans*</u> <u>colonization *in vivo*</u>. To further confirm whether this response mimicked *in vivo* conditions by bypassing canonical type 2 signaling, we repeated the assay using organoids derived from *Stat6^−/-^* mice. Notably, *W. mellicola* supernatants still increased tuft cell area in *Stat6*^−/-^ organoids, whereas IL-13 failed to elicit a response (**Fig. 2d,e and Extended Data Fig. 3a**). Together, these data indicate that *W. mellicola* secretes soluble factor(s) sufficient to drive epithelial lineage differentiation independent of STAT6-mediated type 2 signaling.

**Figure 2.**
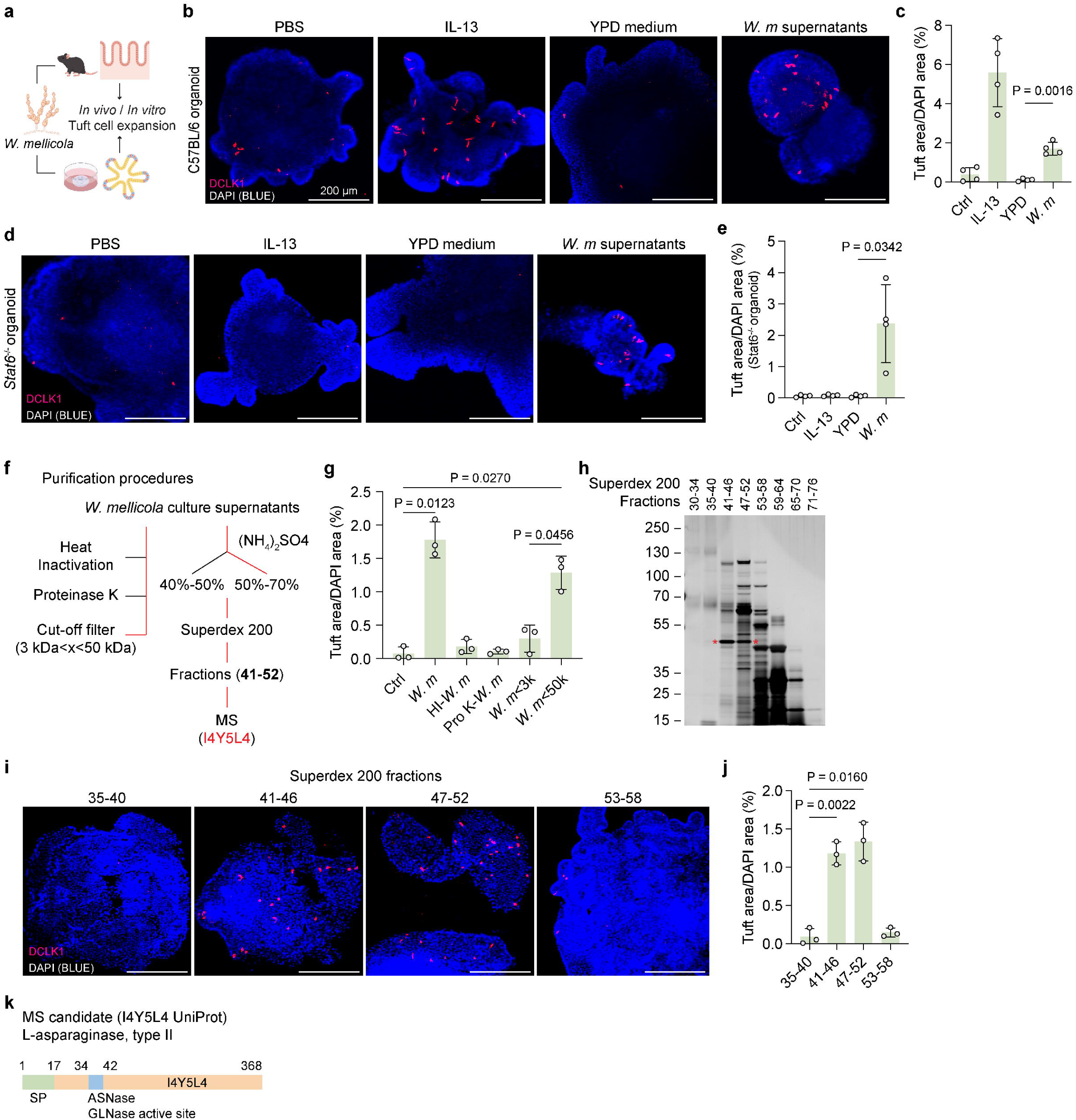
A secreted protein of *W. mellicola* drives tuft cell expansion in intestinal organoids **a,** Schematic of the experimental workflow. Intestinal organoids were exposed to *W. m* supernatants or indicated purified fractions for 3 days to assess tuft cell expansion in vitro. **b,c,** Representative images (**b**) and quantification of DCLK1^+^ tuft cell area (**c**) of wild-type small intestinal organoids treated with PBS (vehicle control, ctrl), IL-13, YPD medium, or *W. m* culture supernatants (*n=4*). Each data point represents one organoid imaged from an independent experiment. **d,e,** Representative images (**d**) and quantification of DCLK1^+^ tuft cell area (**e**) of *Stat6*^−/-^ small intestinal organoids treated with PBS (ctrl), IL-13, YPD medium, or *W. m* culture supernatants (*n=4*). **f,** Purification scheme for the tuft cell inducing factor from *W. m* culture supernatants. **g,** Quantification of DCLK1^+^ tuft cell area in indicated treatment groups. Heat inactivation (HI), Proteinase K digestion (Pro K), 3 and 50 kDa molecular-weight cut-off filtrate (*W.m*<3k, *W.m*<50k) (*n=3*). **h,** Silver-stained SDS-PAGE analysis of Superdex 200 column fractions. Red asterisks indicate the potential candidate enriched in bioactive fractions. **i,j,** Representative images (**i**) and quantification of DCLK1^+^ tuft cell area (**j**) of C57BL/6 small intestinal organoids treated with selected Superdex 200 fractions (35-40, 41-46, 47-52, 53-58) (*n=3*). **k,** Domain architecture of the top MS candidate protein I4Y5L4 (UniProt), annotated as type II L-asparaginase. Data are mean ± s.d. two-sided Welch’s t-test (**c,e**); Brown–Forsythe and Welch ANOVA with Dunnett’s T3 (**g,j**). Scale bars, 200 µm.

Having established that *W. mellicola* culture supernatant contains soluble activity sufficient to drive tuft cell expansion, we next sought to define the biochemical nature of the bioactivity (**Fig. 2f**). We found this activity was sensitive to heat inactivation and proteinase K treatment and was retained in the >3 kDa fraction following ultrafiltration, indicating a proteinaceous factor(s) (**Fig. 2g and Extended Data Fig. 3e,f**). We therefore employed a sequential biochemical purification strategy to purify and identify the bioactivity from *W. mellicola* culture supernatant (**Fig. 2f**). Following ammonium sulfate precipitation, the bioactivity was selectively enriched in the 50-70% fraction, whereas the 40-50% fraction showed minimal activity (**Extended Data Fig. 3g,h**). The enriched material was subsequently resolved by size exclusion chromatography on a Superdex 200 column, with activity eluting in a set of fractions (41-52) that robustly increased tuft cell area, whereas earlier (35-40) and later (53-58) fractions showed minimal activity (**Fig. 2h-j**). Active fractions were analyzed by SDS-PAGE silver staining, revealing a prominent band (marked by an asterisk) between 35-55kDa under reducing conditions (**Fig. 2h**). This band, as well as the other pooled fractions, were analyzed by mass spectrometry. Cross-comparison of these datasets identified a limited set of candidates (**Extended Data Fig. 3i and Raw data table. S1**), among which I4Y5L4, corresponding to a UniProt annotated open reading frame, was consistently detected (**Fig. 2k**).

### A secreted fungal L-asparaginase is sufficient to drive tuft cell expansion

Having identified I4Y5L4 as a candidate bioactive factor secreted by *W. mellicola*, we next tested whether it was sufficient to drive tuft cell expansion. Recombinant His-tagged I4Y5L4 was expressed in Expi293 cells using an N-terminal IL-2 secretion signal and enriched from conditioned medium by Ni–NTA affinity chromatography. The resulting I4Y5L4 preparation and matched control eluate were applied to intestinal organoids (**Extended Data Fig. 4a,b**). The Expi293 expressed I4Y5L4 increased tuft cell area compared to the matched control and resembled the effect of *W. mellicola* culture supernatant (**Fig. 3a,b**), establishing I4Y5L4 as a fungal-derived factor sufficient to drive epithelial tuft cell expansion.

**Figure 3.**
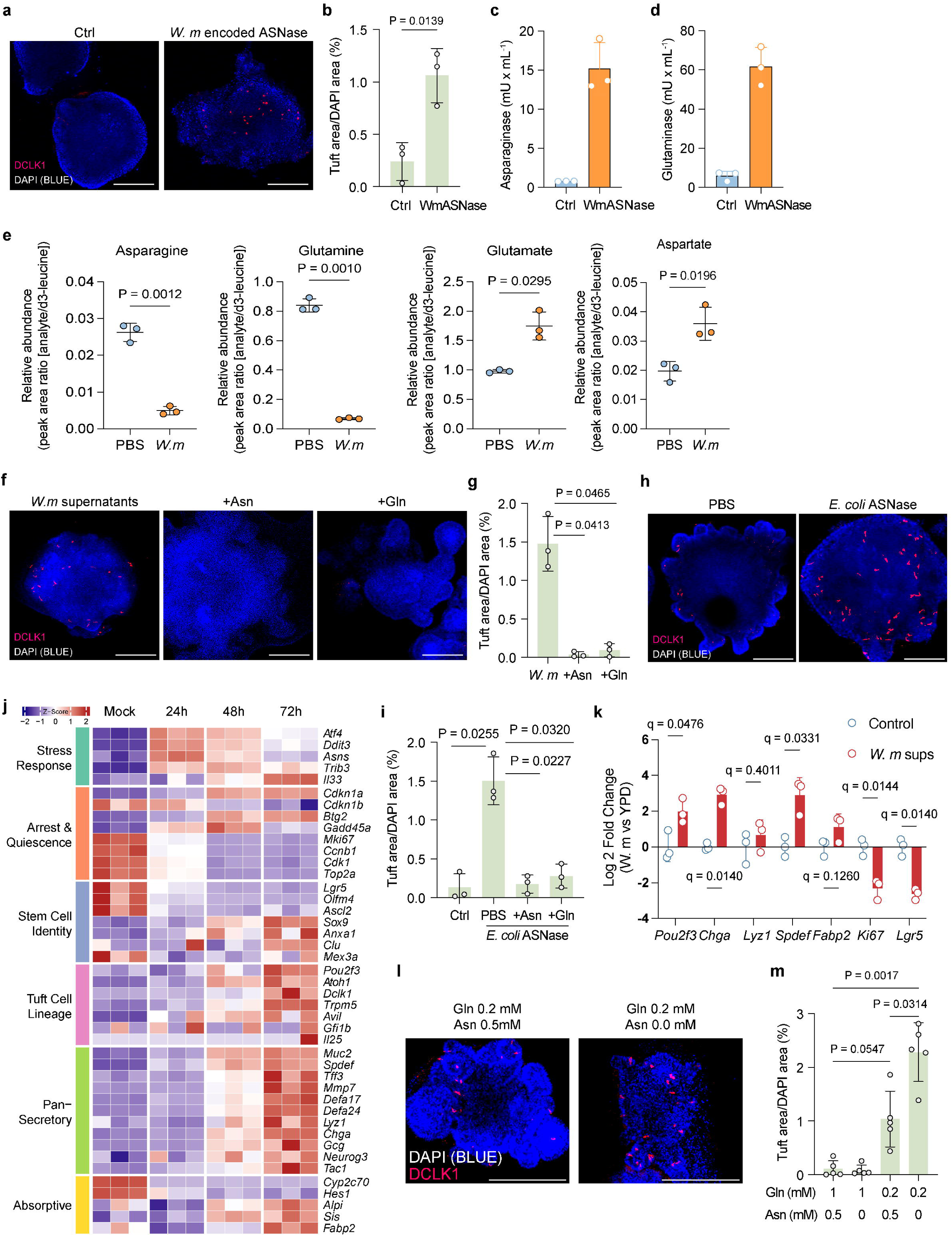
Microbial L-asparaginase promotes tuft cell-associated epithelial response by depleting extracellular asparagine and glutamine **a,b,** Representative images (**a**) and quantification of DCLK1⁺ tuft cell area (**b**) of C57BL/6 small intestinal organoids treated with control eluate (Ctrl) or Ni-NTA enriched recombinant *W. mellicola* encoded L-asparaginase (WmASNase) (n=3). **c,d,** Asparaginase (**c**) and glutaminase (**d**) enzymatic activities measured using equal volumes of the WmASNase enriched preparation and matched control eluate *(n*=3 technical replicates). Technical replicates are displayed descriptively, and no statistical test was performed. **e,** Relative abundance of asparagine, glutamine, glutamate and aspartate in organoid culture medium following treatment with PBS or dialyzed *W. mellicola* culture supernatant, measured by LC-MS and shown as ratio of analyte to d3-leucine peak area (*n = 3*). **f,g,** Representative images (**f**) and quantification of DCLK1⁺ tuft cell area (**g**) of organoids treated with *W. m* supernatants alone or supplemented with asparagine (+Asn, 5 mM) or glutamine (+Gln, 5 mM) (*n=3*). **h,** Representative images of organoids treated with PBS or commercial *E. coli* L-asparaginase. **i,** Quantification of DCLK1⁺ tuft cell area in organoids treated with *E. coli* ASNase (0.4 IU ml^−1^) with or without supplemental Asn or Gln (5 mM) (n=3). **j,** Heatmap showing temporal changes (Mock, 24 h, 48 h, 72 h) in gene expression of organoids exposed to *E. coli* ASNase. Grouped by functional categories (stress response, cell cycle arrest/quiescence, stem cell identity, tuft cell lineage, pan-secretory and absorptive programs) (*n* =3). **k,** qPCR analysis of the expression (Log₂ fold change) of a set of intestinal epithelial lineage, stem and proliferation markers in *W. m* supernatant treated organoids versus control medium (normalized with *Eef2*) (n=3). **l,m,** Representative images (**l**) and quantification of DCLK1⁺ tuft cell area (**m**) of organoids cultured in amino acid defined medium containing the indicated concentrations of glutamine (Gln) and asparagine (Asn) (n=5). Data are mean ± s.d. two-sided Welch’s t-test (**b,e**); Multiple unpaired t-tests with Benjamini and Hochberg correction (**k**); Brown–Forsythe and Welch ANOVA with Dunnett’s T3 (**g,i,m**). Scale bars, 200 µm.

I4Y5L4 is annotated in UniProt as a putative asparaginase based on sequence homology (**Fig. 2k**), although its enzymatic activity has not been experimentally validated. Consistent with this annotation, I4Y5L4 shares conserved catalytic motifs with bacterial asparaginases (**Extended Data Fig. 4c**)^53^. To define its biochemical function, we directly assessed the activity of recombinant I4Y5L4 *in vitro* (hereafter referred to as WmASNase). The Ni-NTA enriched protein exhibited robust asparaginase activity and glutaminase activity compared to the matched control (**Fig. 3c,d and Extended Data Fig. 4d,e**), characterizing *Wm*ASNase as a dual-substrate L-asparaginase^54^. <u>Consistent with these enzymatic activities, liquid</u> <u>chromatography–mass spectrometry (LC–MS) analysis of organoid culture medium showed that</u> <u>treatment with *W. mellicola* supernatant significantly reduced extracellular asparagine and</u> <u>glutamine while increasing the corresponding hydrolysis products, aspartate and glutamate (</u>**Fig. 3e**<u>). This paired substrate-product shift confirms active enzymatic conversion of both amino acids in the extracellular culture medium of *W. mellicola*</u>.

To test whether tuft induction reflected amino acid depletion, we supplemented organoid cultures with asparagine and glutamine. Addition of either asparagine or glutamine reversed the effect induced by *W. mellicola* supernatant (**Fig. 3f,g**), linking the bioactivity to amino acid depletion. In contrast, supplementation with the reaction products aspartate or glutamate failed to drive tuft expansion (**Extended Data Fig. 4f**), indicating that depletion of the substrate amino acids, not accumulation of products, underlies the phenotype. Unlike *W. mellicola* induced tuft cell expansion, asparagine or glutamine supplementation had no effect on IL-13-mediated tuft cell expansion, indicating asparagine and glutamine do not generally suppress IL-13-driven tuft cell differentiation (**Extended Data Fig. 4g**). In line with an asparaginase-driven mechanism, treatment of intestinal organoids with a commercially available *E. coli*-derived asparaginase was sufficient to drive robust tuft cell expansion, phenocopying the effects of WmASNase (**Fig. 3h,i**).

Sequence comparison revealed that WmASNase contains catalytic and substrate-binding residues conserved among type II L-asparaginase homologues encoded by *Aspergillus* species and intestinal commensal bacteria, including *Escherichia* and *Bacteroides* species (**Extended Data Fig. 4c**)^55,56^. We next asked whether other fungal culture supernatants could elicit a similar epithelial response. *A. fumigatus*, but not *A. niger*, supernatant increased tuft cell staining in organoids (**Extended Data Fig. 4h**). <u>Previous studies indicate that extracellular asparaginase production varies among Aspergillus strains and culture conditions, with activity detected in</u> some *A. fumigatus* preparations but absent from some *A. niger* isolates^55,57^. This differential <u>response may reflect strain and culture dependent differences in extracellular enzyme production or activity.</u> <u>As fungal-derived pore-forming toxins, such as Aeg-L/Aeg-S from *A.*</u> *alternata*^19^, have also been described to induce type 2 inflammation by causing epithelial <u>damage, we also asked whether *W. mellicola* had similar toxin activity. A search of the available</u> *<u>W. mellicola</u>* <u>genome assembly and predicted proteome did not identify a detectable</u> aegerolysin-family homologue^19^. Moreover, *W. mellicola* supernatant did not significantly <u>increase lactate dehydrogenase release from NCI-H292 cells, whereas *Alternaria alternata*</u> extract treatment did as previously reported (**Extended Data Fig. 5a**)^19^. In intestinal organoids, *<u>Gsdmc</u>* <u>transcripts remained below detection in most PBS and *W. mellicola* supernatant treated samples, and GSDMC protein was not detected under conditions in which IL-13 induced readily</u> detectable expression. (**Extended Data Fig. 5b,c**)^28^. Thus, under the acute conditions tested, <u>the tuft cell response to *W. mellicola* supernatant was not accompanied by detectable cytolysis</u> <u>or GSDMC induction.</u>

<u>To characterize the epithelial response associated with enzymatic glutamine/asparagine</u> <u>depletion</u>, we performed RNA sequencing on intestinal organoids treated with commercially available *E. coli* asparaginase as a standardized enzymatic perturbation. Transcriptomic profiling revealed broad epithelial remodeling, characterized by early activation of the integrated stress response and reduced expression of cell-cycle and stem-associated genes, followed by increased expression of tuft cell and several lineage-associated genes (**Fig. 3j**). Early time points (24-48 h) were characterized by induction of a transcriptional program with activation of the integrated stress response (ISR), including upregulation of *Atf4* and canonical downstream targets (*Asns, Trib3,* and *Ddit3*), concomitant with suppression of proliferative markers (*Mki67, Ccnb1*) and induction of the cell-cycle inhibitor *Cdkn1a*, indicative of proliferative arrest^58,59^. This metabolically arrested epithelial state temporally preceded the subsequent expansion of secretory populations at 72 h, as evidenced by resolving ISR genes and upregulation of the tuft cell transcription factors *Pou2f3* and secretory lineage regulator *Atoh1,* along with the canonical tuft cell genes *Dclk1*, *Trpm5*, and *Avil*. We also observed parallel induction of goblet cell-associated genes including *Muc2*. Expression of *Stat6* and *Il4ra* remained unchanged relative to the expanded tuft cell signature (**Extended Data Fig. 6a**). <u>Thus, asparaginase treatment was</u> <u>associated with an early nutrient stress and reduced proliferation transcriptional signature,</u> <u>followed by later changes in tuft cell and other lineage-associated gene expression programs</u>.

Consistent with the transcriptomic data, RT-qPCR analysis of organoids treated with *W. mellicola* supernatants confirmed similar pattern of upregulation of key tuft cell (*Pou2f3, Dclk1*), secretory progenitor (*Spdef*) and enteroendocrine (*Chga*) markers, with concomitant repression of stem cell marker *Lgr5* and proliferation marker *Mki67*. The absorptive enterocyte marker (*Fabp2*) and Paneth cell (*Lyz1*) remained unchanged (**Fig. 3k and Extended Data Fig. 3a**).

Absorptive enterocytes have higher energetic requirements than secretory lineage cells^60^, <u>and tuft cells have been reported to dedifferentiate and function as emergency stem cells in</u> stress settings^61^. We therefore asked whether the asparaginase-driven secretory lineage <u>expansion observed in the organoids was a result of loss of proliferative stem cell function and</u> <u>subsequent dedifferentiation of tuft cells into the other secretory lineages. Consistent with reduced proliferative capacity, *W. mellicola* supernatant reduced the staining of Ki67 positive</u> epithelial cells in intestinal organoids (**Extended Data Fig. 6b**). However, DCLK1^+^ tuft cells <u>were Ki67 negative at the examined endpoint, whereas discrete Ki67 positive proliferative clusters remained detectable. To functionally test whether the broader epithelial transcriptional</u> response depended on tuft cell dedifferentiation, we treated *Pou2f3^−/-^* organoids with *W. <u>mellicola</u>* <u>supernatant. Increased expression of *Chga* and *Spdef* was retained, whereas *Dclk1*</u> <u>induction was absent, indicating that tuft cells were not required for induction of the broader secretory lineage-associated transcriptional response (</u>**Extended Data Fig. 6c**<u>). Together, these</u> <u>findings define an epithelial response to glutamine/asparagine limitation characterized by early</u> <u>induction of nutrient stress associated genes, reduced epithelial proliferative activity and</u> <u>subsequent induction of a POU2F3-dependent tuft cell program alongside broader changes in</u> <u>lineage associated gene expression</u>.

To directly test whether amino acid availability constrains tuft cell expansion, we cultured intestinal organoids under defined nutritional conditions. While asparaginase treatment depletes both asparagine and glutamine, it remained unclear whether the loss of one or both amino acids was necessary for the phenotype. Under glutamine-replete conditions, asparagine withdrawal alone was insufficient to induce tuft expansion. In contrast, reduced glutamine availability markedly sensitized organoids to asparagine limitation, resulting in significant increase in tuft cell area when both amino acids were limiting (**Fig. 3l,m**). <u>We next tested whether increased tuft</u> <u>cell abundance was a general consequence of individual amino acid restriction. Complete</u> <u>individual withdrawal of serine/glycine, arginine, cysteine, valine, isoleucine, leucine or</u> <u>methionine did not significantly increase tuft cell abundance relative to complete medium</u> (Extended Data Fig. 7a<u>). Thus, among the nutrient conditions examined, no other single amino</u> <u>acid withdrawal produced a response of comparable magnitude to glutamine/asparagine</u> <u>limitation. Because amino acid deprivation can lead to loss of mTORC1 activation, we next</u> <u>tested whether pharmacological mTOR inhibition was sufficient to reproduce the tuft cell</u> <u>response. However, neither rapamycin nor Torin-1 treatment increased tuft cell abundance in organoid cultures at the doses tested (</u>**Extended Data Fig. 7b**<u>). These findings indicate that</u> <u>increased tuft cell abundance is not a uniform response to amino acid deprivation, nor simply</u> <u>due to reduced mTORC1 signaling</u>.

Together, these findings suggest that <u>combined glutamine/asparagine limitation</u> is sufficient to drive epithelial lineage remodeling. Rather than acting through canonical type 2 cytokine signaling, <u>glutamine/asparagine limitation</u> engages an epithelial intrinsic response characterized by integrated stress signaling, cell-cycle arrest, and preferential differentiation toward secretory lineages, especially tuft cells.

### Glutamine and asparagine availability modulates type 2 inflammation *in vivo*

Having shown that asparaginase activity is sufficient to deplete glutamine and asparagine and expand tuft cells in organoids, we asked whether this remodeling of the tuft cell compartment was required for the downstream type 2 cytokine responses associated with *W. mellicola* colonization. To address this, we colonized *Pou2f3*^+/-^ and tuft cell-deficient *Pou2f3^−/-^* mice with *W. mellicola* and quantified colonic cytokines^25,62^. Colonized *Pou2f3*^+/-^ mice exhibited

<u>significant upregulation of colonic IL-5/13 and IL-25, whereas these responses were blunted in</u> *Pou2f3^−/-^* animals (**Fig. 4a,b and Extended Data Fig. 8a**). In contrast, *W. mellicola*-induced colonic IL-33 production remained intact in *Pou2f3^−/-^* mice, suggesting that there are parallel <u>pathways that contribute to alarmin production (</u>**Extended Data Fig. 8b**<u>). While we do not exclude the possibility that epithelial alarmins such as IL-33 contribute to shaping the local inflammatory milieu, these data show that the colonization induced increase in colonic type 2 cytokines is blunted in the absence of tuft cells.</u>

**Figure 4.**
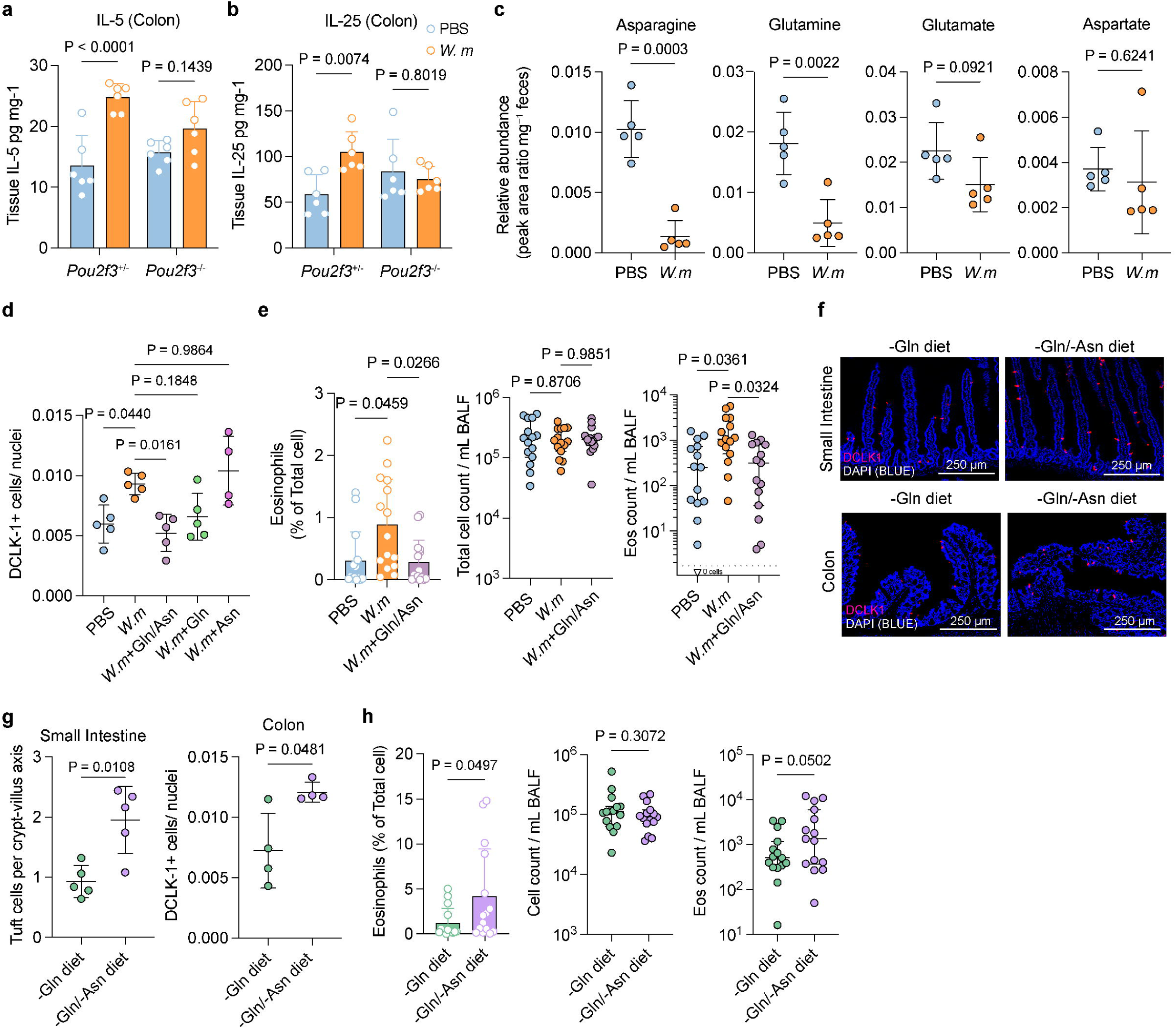
Glutamine and asparagine availability modulates tuft cell abundance and type 2 inflammation **a,b,** ELISA of IL-5 (**a**) and IL-25 (**b**) protein in proximal-mid colon in *Pou2f3*^+/-^ and tuft cell deficient *Pou2f3*^−/-^ mice following colonization with *W. mellicola* (*n=6*). **c,** Relative abundance of asparagine, glutamine, glutamate and aspartate in fecal samples from PBS and *W. mellicola* colonized WT mice, measured by LC-MS and shown as ratio of analyte to d3-leucine peak area per milligram of feces (*n = 5*). **d,** DCLK1^+^ tuft cells quantification of proximal-mid colon sections from SPF mice. The mice were gavaged with PBS or *W. mellicola* and maintained on water supplemented with or without Asn and Gln (Gln 75mM; Asn 75mM, *n=4-5*). **e,** BALF eosinophil frequency, total BALF cell count and eosinophil count following intranasal challenge with *A. alternata* extract, as described in **Extended Data** Fig. 8f, in mice given PBS, *W. mellicola*, or *W. mellicola* together with combined glutamine/asparagine supplementation (*n=15*). Eosinophils were identified as SIGLEC-F⁺CD11b⁺ cells. **f,g,** Representative images (**f**) and DCLK1^+^ tuft cells quantification (**g**) of small intestine (*n=5*) and proximal colon (*n=4*) sections from SPF mice fed a glutamine deficient diet (-Gln) or a diet deficient in both glutamine and asparagine (-Gln/-Asn) for 7 days. **h,** BALF eosinophil frequency, total BALF cell count and eosinophil count following intranasal *A. alternata* challenge in mice maintained on the -Gln or -Gln/-Asn diet (day 7, 9, 11 and 13; mice were sacrificed on day 15 for immunologic analysis) (*n*=15). BALF eosinophil frequency was higher in the −Gln/−Asn group by two-sided Welch’s t-test (P=0.0497) but not by a two-sided Mann-Whitney sensitivity analysis (P=0.1160). Data are mean ± s.d. BALF total cell and eosinophil counts in (**e,h**) are shown as individual values with median and interquartile range. two-way ANOVA with Šídák’s test (**a,b**); Brown–Forsythe and Welch ANOVA with Dunnett’s T3 (**d,e**); two-sided Welch’s t-test (**c,g,h**); Mann-Whitney test (**h**). Scale bars, 250 µm.

To determine whether *W. mellicola* colonization depleted the corresponding asparaginase enzymatic substrates *in vivo*, we measured fecal amino-acid abundance by LC–MS following single-gavage colonization. Fecal glutamine and asparagine were significantly reduced in *W. mellicola* colonized mice compared with PBS treated controls, whereas glutamate and aspartate were not significantly altered (**Fig. 4c**).

To test whether substrate supplementation modified the *in vivo* response to *W. mellicola* colonization, we provided glutamine and asparagine in the drinking water throughout the colonization period. Combined glutamine/asparagine supplementation significantly reduced colonic tuft cell abundance relative to colonized mice receiving control water (**Fig. 4d**). Asparagine supplementation alone had no detectable effect, whereas glutamine alone produced an intermediate reduction that did not reach statistical significance (**Fig. 4d**), consistent with the preferential response to combined glutamine/asparagine limitation observed in organoids.

Combined supplementation also significantly reduced the *W. mellicola* associated increase in IL-25. IL-5 and IL-13 concentrations were also numerically lower in supplemented compared to unsupplemented colonized mice (**Extended Data Fig. 8c**). Importantly, Gln/Asn supplementation did not alter fecal *W. mellicola* DNA abundance measured by qPCR (**Extended Data Fig. 8d**) and did not significantly reduce small intestinal tuft cell expansion induced by systemic IL-4 complex (IL-4c) administration (**Extended Data Fig. 8e**), suggesting that Gln/Asn supplementation does not generally suppress cytokine driven tuft cell differentiation.

Having found that combined Gln/Asn supplementation attenuated the *W. mellicola* associated colonic tuft cell and IL-25 responses and given previous reports that intestinal *W. mellicola* colonization exacerbates allergen induced airway inflammation^37,38,43^, we next asked whether the same intervention affected the subsequent airway response to allergen challenge. Mice were given a single oral gavage with *W. mellicola* and subsequently challenged intranasally with *Alternaria alternata* extract (**Extended Data Fig. 8f**). Combined Gln/Asn drinking water supplementation significantly reduced the *W. mellicola* associated increases in BALF eosinophil frequency and absolute number without significantly changing total BALF cellularity (**Fig. 4e**). Thus, combined Gln/Asn supplementation attenuated both the local colonic type 2 response and the subsequent allergen induced airway eosinophil response upon *W. mellicola* colonization.

Finally, we asked whether removing dietary asparagine under glutamine free conditions, the combination most effective in organoids, was sufficient to increase tuft cell abundance and prime allergic airway inflammation *in vivo*. Guided by the organoid titration showing that reduced glutamine availability sensitized the epithelium to asparagine withdrawal (**Fig. 3l,m**), we compared antibiotic-naive SPF mice maintained on a glutamine-deficient diet (-Gln) with mice fed an isonitrogenous diet lacking both glutamine and asparagine (-Gln/-Asn). After 7 days, mice receiving the -Gln/-Asn diet exhibited a significant increase in tuft cell abundance in the small intestine and a modest increase in proximal colon relative to mice receiving the -Gln diet (**Fig. 4f,g**). Fecal LC-MS analysis revealed significantly lower glutamine levels in mice fed the -Gln/-Asn diet compared to the −Gln diet alone, alongside a non-significant trend toward reduced fecal asparagine (**Extended Data Fig. 8g**). Following intranasal *A. alternata* challenge, mice receiving the −Gln/−Asn diet showed a modest increase in BALF eosinophil frequency, although the statistical support was analysis-dependent (**Fig. 4h**). Absolute eosinophil numbers were numerically higher but did not reach statistical significance, whereas total BALF cellularity was unchanged (**Fig. 4h**). Together, these findings indicate that asparagine withdrawal under glutamine limited conditions increases intestinal tuft cell abundance and suggest a modest effect on the subsequent allergen-induced airway eosinophil response.

Collectively, these results support a model in which luminal glutamine and asparagine availability, associated with fungal colonization or by dietary restriction, promotes tuft cell expansion and may modulate subsequent type 2 allergic inflammation.

## Discussion

Our findings suggest a distinct sensing logic in which epithelial tissues respond to the consequences of microbial metabolic activity. We show that tuft cell expansion following *W. mellicola* colonization proceeds independent of canonical STAT6-dependent type 2 cytokine feedback and is instead associated with <u>glutamine and asparagine</u> depletion resulting from microbial enzymatic activity^23–25,28^. Thus, microbe-driven epithelial remodeling can occur through pathways mechanistically separable from cytokine-dependent amplification loops, in which luminal metabolic cues are associated with epithelial stress programs and lineage remodeling^23,32,63-65^.

By combining epithelial organoid assays with biochemical purification, we identify microbial L-asparaginase as a secreted factor sufficient to induce tuft cell expansion by depleting environmental asparagine and glutamine. Rather than producing a discrete microbial metabolite sensed by a dedicated receptor, asparaginase reshapes the local nutrient environment, suggesting diminished resource availability can act as a cue linking microbial metabolism to epithelial fate decisions. Amino acid depletion was accompanied by an epithelial remodeling program characterized by transient activation of the integrated stress response, proliferative arrest, and preferential commitment towards secretory lineages. <u>These findings are</u> <u>compatible with a model in which microbe-driven depletion of glutamine and asparagine triggers</u> <u>a metabolic stress response that accompanies epithelial lineage remodeling. That this response</u> <u>was not significantly reproduced by withdrawal of several other amino acids or by mTOR</u> <u>inhibition suggests some specificity beyond generic stress, but whether the stress response is</u> <u>required for tuft cell expansion remains to be tested.</u>

Tuft cells have been reported to acquire regenerative stem cell activity following epithelial injury^64^. However, induction of other epithelial-lineage associated genes following *W. mellicola* supernatant treatment was retained in POU2F3-deficient organoids, indicating that this transcriptional response does not require tuft cells as regenerative intermediates. However, these findings do not exclude a contribution from tuft cell plasticity in wild type epithelia, and defining the cellular origins of the expanded secretory lineage will be an important question for future studies.

This mechanism may expand current models of epithelial sensing of microbes. Whereas defined microbial metabolites such as succinate activate tuft cells through GPCR-mediated detection, nutrient depletion represents sustained metabolic imbalance rather than acute ligand recognition. Our observations suggest that epithelial cells integrate multiple forms of environmental information, including microbial products and resource availability, to regulate secretory lineage outputs. Whether amino acid scarcity directly activates tuft cells, in addition to promoting their expansion, remains unresolved and will require identification of the upstream pathways linking metabolic imbalance to tuft cell signaling.

Beyond microbial cues, nutritional perturbations are increasingly recognized as regulators of intestinal epithelial composition. <u>Removing asparagine from a glutamine-free diet</u> <u>increased tuft cell abundance in both the small intestine and proximal colon, indicating that</u> <u>asparagine availability can modulate the tuft cell compartment when dietary glutamine is absent.</u> <u>Intestinal epithelial cells can synthesize asparagine through ASNS, which uses glutamine as the</u> <u>nitrogen donor, and the early induction of *Asns* in asparaginase treated organoids may</u> <u>represent a compensatory response to extracellular amino acid depletion (</u>**Fig. 3j**<u>). Reduced glutamine availability could therefore increase dependence on extracellular asparagine,</u> potentially explaining the preferential response to combined glutamine/asparagine limitation^66^. These findings suggest that tuft cell expansion may represent part of a broader nutrient-responsive epithelial adaptation program engaged under conditions of metabolic stress^67^. Within this framework, microbial enzymatic activity may act as a local driver of nutrient scarcity that engages host metabolic stress response pathways. In the context of fungal colonization, our results suggest a previously unrecognized epithelial adaptation axis that links amino acid depletion to epithelial differentiation and immune responses. Together, these findings suggest that host tissues can respond to microbe-driven changes in resource availability, raising the possibility that metabolic remodeling of the local environment acts as a mode of host-microbe communication.

## Methods

### Mice

Germ-free C57BL/6NTac mice were bred and maintained in the National Institute of Allergy and Infectious Diseases (NIAID) Microbiome Program gnotobiotic animal facility. C57BL/6 SPF mice were purchased from Taconic. *Stat6*^−/-^ (005977) mice and *Pou2f3*^−/-^ (037040) were purchased from the Jackson Laboratory. IL-13 reporter mice (Smart13)^45^, IL-25 reporter mice (Flare25)^23^ were provided by Y. Belkaid. All mice were bred and maintained under germ-free or pathogen-free conditions at an American Association for the Accreditation of Laboratory Animal Care-accredited animal facility at NIAID and housed following the procedures outlined in the Guide for the Care and Use of Laboratory Animals (temperature, from +20 to +24 °C; humidity, 30-70%; 14 h light/10 h dark). All experiments were performed at NIAID under an animal study proposal (LHIM-4E) approved by the NIAID Animal Care and Use Committee. For L-asparagine-adjusted diets, mice were given a control amino-acid diet (<u>referred as -Gln diet</u>; 0% glutamine, 0.6% asparagine, TD.01084, Inotiv), an asparagine-deficient diet (<u>referred as -Gln/-Asn diet</u>; 0% glutamine, 0% asparagine, TD.160365, Inotiv). All diets were isonitrogenous and contained similar calorie densities^68^. Sex- and age-matched mice between 6 and 12 weeks of age were used for each experiment. Littermate controls were used to compare the protein level of intestinal type 2 cytokines between *Pou2f3*^+/-^ and *Pou2f3*^−/−^ mice upon *W. mellicola* colonization. Littermate controls were used to compare tuft cell expansion between *Stat6*^+/+^ and Stat6^−/−^ mice upon *W. mellicola* colonization.

### Fungal inoculation and colonization

Fungal cultures of *Wallemia mellicola* (ATCC 42694), *Aspergillus niger* (ATCC 16888), *Aspergillus fumigatus* (ATCC MYA-4609, AF 293) were obtained from Microbiologics, Inc. *Candida albicans* (SC5314) was recovered from laboratory maintained frozen stock. *W. mellicola*, *A. niger* and *A. fumigatus* were grown on yeast extract–peptone–dextrose (YPD) agar for 7 days at 23 °C (*W. mellicola*) or 37 °C (*A. niger* and *A. fumigatus*). *C. albicans* was grown on YPD agar at 30 °C for 2 days. *W. mellicola* conidia suspensions were generated by scraping a YPD agar plate with mature fungal culture growth with 40 ml sterile water, passing through a 40 μm filter to exclude hyphal fragments as previously described^38^. Conidia were centrifuged at 2000 g for 5 minutes, resuspended in 1 ml sterile water, counted using hemocytometer, and the volume of water was adjusted to produce a 5 × 10^7^ conidia/ml suspension for gavage. For liquid culture, fresh *W. mellicola* conidia were inoculated into 200 ml YPD liquid media (final density 1 × 10^5^ conidia ml^−1^) and placed in dark at 23°C for 15 days without shaking. Fresh *A. niger and A. fumigatus* conidia were inoculated into 10 ml YPD liquid media and placed at 37°C, 220 rpm shaking for 3 days. A single colony of *C. albicans* SC5314 was inoculated into 10 ml YPD broth and cultured at 30 °C with shaking at 220 rpm for 2 days. The culture supernatants were collected by centrifugation (10,000 g, 10 min) and passed through a 0.22 μm filter for subsequent use.

For fungal colonization, SPF mice received cefoperazone (0.5 mg ml^−1^; Thermo Scientific <u>Chemicals) in their drinking water for 7 days and were then administered a single oral gavage of</u> either (1 × 10^7^) *W. mellicola* conidia^38^ or (1 × 10^7^) live *C. albicans* SC5314 yeast cells^51^. <u>Control mice received an equivalent volume of vehicle. Cefoperazone water was replaced with regular drinking water 4 h after gavage. For germ-free experiments, mice received two oral</u> gavages of 5 × 10^6^ *W. mellicola* conidia (day 1 and day 3) without antibiotic pretreatment and <u>were collected 7 days after the second gavage. Germ-free control mice received an equivalent</u> <u>volume of PBS on the same schedule</u>.

For amino acid supplementation, l-glutamine and/or l-asparagine were dissolved in drinking water at 75 mM each. For fungal experiments, supplementation began 3 days before oral gavage with *W. mellicola*, with the amino acids added to cefoperazone drinking water. Four hours after gavage, cefoperazone water was replaced with regular drinking water containing the same amino-acid supplementation, which was maintained until tissue collection. For IL-4c experiments, supplemented water was provided beginning 3 days before the first injection and maintained until tissue collection. Control mice received unsupplemented drinking water on the same schedules. IL-4 complexes (IL-4c) were generated by combining recombinant mouse IL-4 (5 µg per mouse; PeproTech, 214-14) with InVivoMAb anti-mouse IL-4 antibody (25 µg per mouse; clone 11B11, Bio X Cell) in sterile PBS. The mixture was incubated for 30 min at room temperature and adjusted to a final volume of 200 µl per mouse. Mice received three intraperitoneal injections at 48 h intervals on days 0, 2 and 4. Control mice received 200 µl PBS on the same schedule. Tissues were collected on day 7.

### Purification of *W. mellicola* tuft cell inducing activities

To determine the biochemical nature of the bioactivity in the *W. mellicola* culture supernatants, we performed a series of treatments, including heat inactivation, proteinase K treatment, and ultrafiltration. For heat inactivation, the *W. m supernatants* were incubated at 80 °C for 20 min. Proteinase K treatment was carried out by adding 3 mg ml^−1^ of Proteinase K-agarose (Sigma) at 37 °C for 1 h under agitation. The proteinase K-agarose was then removed by centrifugation (10,000 g, 1 min). For ultrafiltration, the supernatant was passed through a 3 kDa, 50 kDa, 100 kDa cut-off ultrafiltration tube (Millipore) and centrifuged at 4,000*g* at 4 °C. The filtrate and retentate were collected separately for further analysis.

To purify the bioactive protein from *W. mellicola* culture supernatants, the supernatants were subjected to a serial (NH4)_2_SO_4_ precipitation at 40-50%, 50-60% and 60-70% saturation, followed by centrifugation at 10,000*g* for 20 min at 4 °C to collect the insoluble pellets as described previously^69^. The pellets were dissolved in PBS and dialyzed (3.5k, Slide-A-Lyzer, Thermo Fisher) against PBS to remove the (NH4)_2_SO_4_, then applied to a HiLoad 16/600 Superdex 200 prep grade (Cytiva).

Active fractions and non-active fractions were resolved on NuPAGE 4-12% bis-tris gel. Marker labels indicate nominal molecular weights (PI26619, Thermo Scientific). Silver staining was performed using the Pierce Silver Stain Kit (Thermo) according to the manufacturer’s instructions. Potential candidate protein bands were excised from the gel and subjected to mass spectrometry analysis, followed by comparative analysis (**Raw data table. S1**). Mass spectrometry was performed by NIAID Research Technologies Branch (RTB) Protein & Chemistry Section.

For immunoblotting, proteins were transferred to PVDF membranes, blocked and incubated with primary antibodies (anti-his antibody, MA1-135; anti GSDMC2/3, ab229896; anti-beta-actin, sc-47778), followed by the fluorophore-conjugated secondary antibodies. Signals were detected using Bio-Rad ChemiDoc MP.

### Cloning, expression, and enrichment of WmASNase proteins

To purify the *W. mellicola* encoded WmASNase (NCBI Gene ID: 18471820; UniProt ID: I4Y5L4), WmASNase sequence was PCR amplified from *W. mellicola* cDNA and was cloned (Gibson Assembly kit, NEB) into a pcDNA3.1 vector (Invitrogen, Carlsbad, CA, USA) under the cytomegalovirus (CMV) promoter and were used for the expression in Expi293 cells (Gibco, A14635). An N-terminal IL-2 signal peptide was included to promote secretion, and an octa-histidine (8xHis) tag at the C terminus was added. Conditioned medium was collected from transfected Expi293 cultures and clarified by centrifugation at 4,500 g at 4 °C for 30 min. The clarified medium was concentrated by 3 kDa cut-off ultrafiltration tube and dialyzed against Ni-NTA binding buffer (50 mM Tris-HCl, pH 7.5, 5 mM imidazole and 300 mM NaCl; 3.5k, Slide-A-Lyzer, Thermo Fisher). The resulting solutions were incubated with Ni-NTA affinity beads at 4 °C. After binding, the beads were washed with buffer containing 50 mM Tris-HCl, pH 7.5, 10-30□mM imidazole and 300 mM NaCl to remove nonspecifically bound proteins. Bound proteins were eluted with 50 mM Tris-HCl, pH 7.5, 500 mM imidazole and 300 mM NaCl and dialyzed overnight against 50 mM Tris-HCl, pH 7.5, and 100 mM NaCl. Conditioned medium from Expi293 cells transfected with empty pcDNA3.1 vector was processed identically to generate the matched control Ni-NTA eluate.

Primers used for Gibson Assembly:

pcDNA3.1 with IL-2 signal peptide F: gggtcagggtcacaccatcac

pcDNA3.1 with IL-2 signal peptide R: actgtttgtgacaagtgcaagaattagt

WmASNase F: actaattcttgcacttgtcacaaacagtcaagaagaaccaaaggtaccaaacgt

WmASNase R: gtgatggtgtgaccctgacccttggtggaagattgatgaacgcaag

### Glutaminase and asparaginase activity assay

Glutaminase activity measurement was performed following the instruction manual of the Glutaminase (GLS) Activity Assay Kit (Fluorometric) (Abcam, ab284547). Asparaginase activity measurement was performed following the instruction manual of the Asparaginase Activity Assay Kit (Colorimetric) (Abcam, ab107922). For recombinant WmASNase, 10 μl of the Ni–NTA enriched WmASNase preparation or matched empty vector control eluate was used for the asparaginase assay, and 5 μl was used for the glutaminase assay. Activities were calculated according to the respective kit instructions and expressed as mU/ml. 1 mU corresponds to 1 nmol/min of generated product under the assay conditions. Protein concentration was not determined, the values represent relative activity per unit volume of eluate.

### Mouse intestinal organoid culture

Duodenum-jejunum or proximal colonic crypts were isolated from WT, *Stat6*^−/-^ or *Pou2f3*^−/-^ mice for organoid preparation. The intestine tissue (2 cm^2^ region of tissue) was washed three times in PBS, cut into small pieces, incubated in digestion buffer (complete DMEM/F12, 2 mg ml^−1^ collagenase type I and 50 μg ml^−1^ gentamicin) for 30 min at 37 °C and followed by mechanical dissociation using 19G/1ml syringe. The isolated crypts were filtered through 70 μm cell strainer and washed with complete DMEM/F12 with centrifugation (200 g, 5 min). The crypts were embedded in 20μl growth factor reduced basement membrane matrix (Corning), added into each well of a 24 well plate and incubated for 15 min at 37 °C. After Matrigels were solidified, warmed 50% L-WRN conditioned media from L-WRN cells (CRL 3276) based on Advanced DMEM/F12 (Gibco 12634010) were added^70^. These conditioned media were supplemented with 10 μM ROCK inhibitor (Y27632, MedChemExpress) and 10 μM TGF-β type I receptor inhibitor (SB431542, MedChemExpress). The medium was changed every two days until the following use of cultured organoids. The organoids were used for experiments after at least 3 passages.

To evaluate the effect of fungal culture supernatant on the organoid, starting on day 4-5 of culture, organoid medium (500 μl in 24-well plate) was treated with 10 μl of indicated supernatants obtained described above, recombinant murine IL-13 (10 ng ml^−1^) (PeproTech) or *E. coli* L-Asparaginase (0.4 IU/ml, MCE). 72 h after treatment, organoids were collected for fluorescence microscopy. For mTOR inhibition, organoids were treated on day 4–5 of culture with rapamycin (50 nM; MCE) or Torin 1 (200 nM; MCE). To evaluate the effect of asparagine, glutamine and other amino acids on the organoid, the organoid was cultured using amino acid defined DMEM/F12 medium (USBiological Life Sciences, D9807-02) supplemented with essential and nonessential amino acid (Thermo Scientific Chemicals) following manufacturer’s protocol for 72h. The amino acid defined culture media was also supplemented with R-spondin-1 (500 ng ml^−1^, MCE), Noggin (100 ng ml^−1^, MCE), Wnt3a (recombinant) (100 ng ml^−1^, Thermo Fisher Scientific).

For whole-mount immunostaining^32^, organoids were retrieved from Matrigel by soft pipette and transferred to 1.5 ml centrifuge tubes. Organoids were then fixed in 4% paraformaldehyde (Electron Microscopy Sciences) for 60 min at room temperature. Organoids were then blocked and permeabilized for 30 min using staining buffer (1x Tris-Buffered Saline, 1% Triton X-100 and 5% BSA). Organoids were incubated overnight at 4 °C with anti-DCAMKL1 (1:300; Abcam, ab31704) or anti-Ki67 (PE, Biolegend, 151209). Organoids were washed 3 times for 5 min with staining buffer at room temperature. Organoids were incubated with anti-rabbit-488 or anti-rabbit-cy3 (1:800; Invitrogen) in staining buffer for 60 min and washed 3 times for 5 min with staining buffer. Organoids were stained with DAPI for 5 min at room temperature and washed twice with buffer. Organoids were mounted using Andwin Aqua-mount (Thermo). Organoid images were acquired on Leica SP8 microscope or Vectra Polaris and analyzed using ImageJ (FiJi,1.54p) by determining the percent area coverage of DCLK1^+^ cells over total DAPI area. Each data point shows one representative organoid, imaged from an independent experiment.

For transcriptional analysis, organoids were collected for RNA isolation using TRIzol reagent. SuperScript IV Reverse Transcriptase (Invitrogen) and PowerTrack SYBR Green Master Mix (Applied Biosystems) were used for RT-qPCR analysis. The expression level for each gene was internally normalized to the *Eef2* housekeeping gene first and then normalized to the control group.

Primers used for qPCR are listed as follows:

*Dclk1* (TACCGACGCTATCAAGCTGGA, GGTAACGGAACTTCTCTGGTCC); *Pou2f3* (GTTCGCCAAGACCTTCAAGCAG, GCGAGATGGTAGTCTGGCTGAA); *Lyz1* (TACAACCGTGGAGACCGAAGCA, TGGCTGCAGTGATGTCATCCTG); *Spdef* (CACGTTGGATGAGCACTCGCTA, AGCCACTTCTGCACGTTACCAG); *Chga* (AGAACCAGAGCCCTGATGCCAA, CTCTGTGGTTGCCTCAAAGCCA); *Fabp2* (TCCCTACAGTCTAGCAGACGGA, CCAGAAACCTCTCGGACAGCAA); *Mki67* (GAGGAGAAACGCCAACCAAGAG, TTTGTCCTCGGTGGCGTTATCC); *Lgr5* (AGAGCCTGATACCATCTGCAAAC, TGAAGGTCGTCCACACTGTTGC); *Gsdmc1* (CTCGGACCTGCTAAAAGGAAGG, GCATCTGACAGGCATTTGACA); *Gsdmc2/*3 (GCGGGAAGGTCGGAAAAGTA, AGTGGGTTCGGAAGCAGAAG); *Eef2* (CAGAAGTACCGTTGTGAGCTGC, GTCAGAGGTTGGCACCATCTTG).

### Isolation of intestinal epithelial cells and intestinal lamina propria

Intestinal epithelial cells and lamina propria cells isolation were performed as previously described^24^. To collect epithelial cells, duodenum-jejunum or proximal-mid colonic tissues were collected, Peyer’s Patches were removed, opened longitudinally, washed off fecal contents with ice-cold PBS. The tissue was gently agitated at 4°C in PBS, 2% FBS, 5mM EDTA, 1mM DTT for 10 min. The tissue was then transferred into pre-warmed PBS, 2% FBS, 5mM EDTA and shaken at 200rpm for 15 minutes at 37°C, followed by vigorous shaking to remove epithelial cells into the supernatants. This was repeated and epithelial cells from both supernatants were combined and washed with PBS. The epithelium cells were then digested in DMEM containing 10% FBS, 0.5 units ml^−1^ Dispase II (Gibco), 50 µg ml^−1^ DNase I (Roche) for 10 minutes at 37°C. The resulting solution was passed through 40 µm strainer and washed with PBS, 2% FBS, 1mM EDTA.

To collect lamina propria cells, the intestinal tissues were collected, and epithelial cells were removed as described above. The remaining tissue was then minced and digested in RPMI 10% iFBS, 0.1 units ml^−1^ Dispase II (Gibco), 50μg ml^−1^ DNase I (Roche), collagenase II (Gibco) (0.25mg ml^−1^ for small intestine, 0.5mg ml^−1^ for colons). Tissue was digested at 37 °C for 60 minutes, with mechanical disruption by pipetting every 15 minutes. Digested tissue was mashed and passed through a 70 μm strainer and washed with PBS, 2% FBS, 1mM EDTA.

### Airway allergy model

Allergic inflammation was induced by intranasal administration of *Alternaria alternata* extract (Greer Laboratories, Inc.; 2 μg/dose in 40 μl of sterile PBS) as indicated in the figure legends. Bronchoalveolar lavage fluid (BALF) was recovered by gentle repeated flushing of the 1 ml saline solution into the trachea, and aspirating the return lavage fluid (PBS, 0.1 mM EDTA). This was repeated twice for each mouse with >80% return (1.6 ml) defined as an adequate BAL. Cells were collected and resuspended for flow cytometry staining. Total cells were counted using Countess 3 (Thermo). Eosinophil counts were calculated as total BALF cell count x eosinophil frequency.

### Flow cytometry

The resulting single cell suspensions were first Fc blocked with anti-CD16/CD32 (clone 93, Biolegend) before staining (all antibodies are from Biolegend unless otherwise stated). For eosinophils: BUV 395-(BD) or Spark UV387-conjugated anti-CD45 (clone 30-F11), BV510-conjugated anti-CD90.2 (clone 30-H12), BUV563-conjugated anti-B220 (clone RA3-6B2, Invitrogen), BV786-conjugated anti-Siglec-F (clone E50-2440), Alexa Fluor 700 conjugated anti-CD11b (clone M1/70), APC-Cy7-conjugated anti-CD11c (clone N418). Ghost Dye UV 450 (Cytek) was used to exclude dead cells (Live/CD45^+^/CD90.2^−^/B220^−^/SiglecF^+^/CD11b^+^). For lamina propria cells: BUV395-conjugated anti-CD45 (clone 30-F11, BD), BUV737-conjugated anti-TCR beta (clone H57-597), BUV805-conjugated anti-CD4 (clone GK1.5), FITC-conjugated anti-CD90.2 (clone 30-H12), BB700-conjugated anti-Gata3 (clone L50-823), PE-conjugated anti-human CD4 (clone RPA-T4), Alexa Fluor 700 conjugated anti-KLRG1 (clone 2F1). Ghost Dye UV 450 (Cytek) was used to exclude dead cells (ILC2: Live/CD45^+^/CD90.2^+^/TCR beta^−^ /Gata3^+^; Th2: Live/CD45^+^/CD90.2^+^/TCR beta^+^/CD4^+^/Gata3^+^). <u>IL-13 reporter expression in ILC2s</u> <u>and Th2 cells was assessed by surface staining for human CD4 in Smart13 mice, which carry</u> <u>an *Il13*-IRES–huCD4 reporter cassette</u>. For epithelial cells, single cell suspension was initially Fc blocked with anti-CD16/CD32 (clone 93, Biolegend). Alexa Fluor 647-conjugated anti-Ep-CAM (clone G8.8, Biolegend). Ghost Dye UV 450 (Cytek) was used to exclude dead cells.

### Immunofluorescence of tissue sections

Small intestine or proximal-mid colon were cut and flushed with PBS. Tissues were fixed in 4% paraformaldehyde (PFA; Electron microscopy sciences) for 2 h at room temperature and incubated in 30% (w/v) sucrose-PBS solution overnight at 4 °C. Tissues were then coiled into ‘Swiss rolls’ and embedded in optimal cutting temperature compound (OCT; VWR, catalog number 25608-930) on dry ice. OCT-embedded tissues were cut into 10 μm sections using Cryostat (Leica, catalog number CM3050 S) and stored at −80 °C. Sections were then permeabilized and blocked for 30 min using staining buffer (1x Tris-Buffered Saline, 1% Triton X-100 and 5% BSA). Sections were incubated overnight at 4 °C with anti-DCAMKL1 (1:300; Abcam, ab31704), followed by incubation with anti-rabbit-488 or anti-rabbit-cy3 (1:800; Invitrogen) in staining buffer for 60 min and washed 3 times with staining buffer. Sections were stained with DAPI for 5 min at room temperature and washed twice with buffer. Sections were mounted using Andwin Aqua-mount (Thermo). Images were acquired on Leica SP8 microscope or Vectra Polaris and analyzed in Qupath (ver 0.7.0)^71^. For small intestinal tissue, 50 crypt–villus axes were counted per section from each mouse and shown as cells per crypt-villus axis. For colonic sections, epithelial regions of interest were delineated in QuPath based on crypt architecture and tissue boundaries, excluding the submucosa and muscularis. DCLK1⁺ cells were normalized to the number of DAPI⁺ nuclei within the epithelial region of interest.

### Tissue preparation and cytokine measurement

Duodenum-jejunum or proximal-mid colon were cut and flushed with PBS. Protein lysates from intestinal tissue were generated as described before^32^. Intestinal tissues were collected and excised to small pieces in homogenization tubes containing 0.5mm diameter glass homogenizer beads and lysis buffer (20 mM Tris pH 7.4, 120 mM NaCl, 1 mM EDTA, 0.5% Triton-X-100, 1x protease inhibitor cocktail [Roche]). Supernatants from the homogenates were collected following brief centrifugation. Cytokine protein concentrations were measured by ELISA (IL-5, IL-13, IL-17E and IL-33 Duo-Set; R&D Systems). Cytokine protein concentration in the lysate (pg ml^−1^) was normalized by the total protein concentration (mg ml^−1^) in the sample quantified using the Pierce BCA Protein Assay Kits (pg mg^−1^).

#### NCI-H292 cell culture and LDH release assay

NCI-H292 human lung epithelial cells (CRL 1848, Gift from Jatin Vyas, Columbia University) were maintained in RPMI with 10% FCS at 37 °C in a humidified atmosphere containing 5% CO_2_. Cells were seeded into 24-well plates at 250,000 cells per well and allowed to adhere overnight. Cells were treated for 30 min with PBS, *W. mellicola* supernatant (PBS dialyzed, diluted 1:200), or *Alternaria alternata* (30 µg/ml). Following treatment, culture supernatants were collected and the corresponding cells were lysed using RIPA buffer. LDH activity in paired culture supernatants and cell lysates was measured using a CyQuant LDH Activity Kit (Thermo), with absorbance recorded at 490 nm. Relative LDH release was calculated as the absorbance of the culture supernatant divided by the absorbance of its corresponding cell lysate and multiplied by 100.

#### LC-MS analysis of amino acids in organoid culture medium and fecal samples

To analyze relative amino acid abundance in fecal samples, 1-2 fecal pellets were weighed and homogenized in 250 μl of 50% (v/v) methanol in water. A 100 μl aliquot of the resulting supernatant was mixed with 5 μl of 1 mM d3-leucine internal standard, lyophilized and reconstituted in 40 μl of 50% (v/v) methanol in water before LC–MS analysis. Sample peak areas were normalized to the d3-leucine internal-standard peak area and to the starting fecal mass. Data are reported as relative abundance.

To analyze relative amino acid abundance in organoid culture medium, *W. mellicola* culture supernatant was dialyzed (3.5k, Slide-A-Lyzer, Thermo Fisher) against PBS overnight. The organoids were then treated with dialyzed *W. mellicola* culture supernatant or PBS for 3 days. 15 μl of organoid L-WRN medium (treated with *W. m* sups or PBS for 3 days) was mixed with 15 μl of 100% methanol and 0.4 μl of 1 mM d3-leucine internal standard before LC–MS analysis. Relative abundance was calculated as the ratio of the analyte peak area to the d3-leucine peak area.

Chromatographic separation was performed using an Agilent 1290 Infinity II UHPLC system fitted with an Atlantis Premier BEH Z-HILIC VanGuard FIT column (1.7 μm, 2.1 × 100 mm; Waters). Mobile phase A consisted of 20 mM ammonium carbonate and 5 μM medronic acid in water, and mobile phase B consisted of 10% mobile phase A and 90% acetonitrile. The gradient was programmed as follows: 0 min, 95% B at 0.18 ml/min; 14 min, 55% B at 0.18 ml/min; 15–19 min, 20% B at 0.18 ml/min; 19.5–22 min, 95% B at 0.18 ml/min; and 25 min, 95% B at 0.40 ml/min. The total run time was 29 min. The column and autosampler temperatures were maintained at 40 °C and 4 °C, respectively, and the injection volume was 3 μl. The UHPLC system was coupled to a timsTOF Pro mass spectrometer equipped with an ionBooster electrospray ionization source (Bruker). Data were acquired in positive ion mode with trapped ion mobility spectrometry enabled. The mass axis was calibrated at the beginning of each sample run, and data were acquired using Compass HyStar software (Bruker). Metabolites were identified and peak areas integrated using MetaboScape and TASQ software (versions 2022–2024b; Bruker).

### Bulk RNA-seq and analysis

Intestinal organoids were treated with *E. coli* L-asparaginase (0.4 IU ml^−1^) and collected at 24, 48 and 72 h, alongside with PBS control (collected with 72 h sample). RNA-seq libraries were prepared and sequenced by Ampseq. Total RNA quality and integrity were assessed using the Agilent TapeStation system (Agilent Technologies) prior to submission for sequencing. Poly(A) mRNA enrichment was performed using oligo(dT) beads. Sequencing libraries were constructed using the VAHTS Universal V10 RNA-seq Library Prep Kit for Illumina according to the manufacturer’s protocol. Cluster generation and paired-end sequencing were performed on the Element Biosciences AVITI platform using a 2 × 150 cycle sequencing kit. Raw sequencing reads were processed using the *M. musculus* reference genome (mm39/GRCm39). High-quality reads were aligned to the reference genome using STAR (v2.7.11) with default parameters unless otherwise specified. Gene-level quantification was performed using Salmon (v1.10.2). Heatmaps were constructed using the ComplexHeatmap (2.22.0) R package based on TPM values. Gene-level counts were analysed in R (4.4.2) with DESeq2 (1.46.0).

#### Fecal microbiome shotgun sequencing

Fecal samples from untreated mice and mice that received cefoperazone for 7 days followed by a 7-day recovery period (n = 5 per group) were collected in Transnetyx Microbiome stabilization tubes and processed by Transnetyx (Cordova, Tennessee, USA). DNA was extracted using the DNeasy 96 PowerSoil Pro QIAcube HT protocol (Qiagen). Libraries were prepared using KAPA HyperPlus chemistry with unique dual indexes and sequenced on an Illumina NextSeq 2000, targeting 2 million paired-end read pairs (2 x 150 bp) per sample. FASTQ files were analysed using One Codex against the One Codex Database 2026. Reads were classified by exact 31-mer matching after host-read and sequencing-artifact filtering^72^. The fungal sequencing signal was determined from the One Codex “Reads with Children” count for the kingdom Fungi and expressed per 10^6^ classified reads:

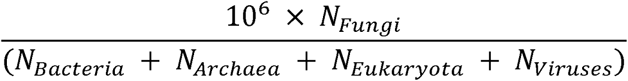

Fungal class-level Shannon diversity and Bray-Curtis dissimilarities were calculated using vegan (2.7.3) in R. Principal-coordinate analysis was performed by weighted classical multidimensional scaling with Lingoes correction. Univariate comparisons between groups were performed using two-sided exact Wilcoxon rank-sum tests. Differences in community composition were assessed by PERMANOVA with exact enumeration of group-label permutations, and homogeneity of multivariate dispersion was evaluated by PERMDISP.

#### Extraction of fungi genomic DNA from fecal samples

Fungal DNA was extracted from 1-2 fecal pellets following Zymolyase treatment and bead beating using the Quick-DNA Fecal/Soil Microbe 96 MagBead Kit (Zymo Research) as previously described^38^. Pan-fungal qPCR signals were normalized to fecal mass. *W. mellicola* specific abundance was quantified using a standard curve generated from purified *W. mellicola* genomic DNA.

FungiQuant (GGRAAACTCACCAGGTCCAG, GSWCTATCCCCAKCACGA) *W. mellicola* (GGCTTAGTGAATCCTTCGGAG, GTTTACCCAACTTTGCAGTCCA)

### Statistical analysis

Quantitative data were represented as mean ± s.d. unless stated otherwise. Comparisons between two independent groups were performed using two-sided unpaired Welch’s t-tests or unpaired two-sided Mann-Whitney tests. Comparisons of multiple gene qPCR were performed using multiple unpaired two-sided Welch’s t-tests were run followed by Benjamini and Hochberg correction (q, adjusted P). Comparisons involving more than two groups were performed using Brown-Forsythe and Welch ANOVA followed by Dunnett’s T3 multiple-comparisons test. Experiments involving two independent factors were analyzed using two-way ANOVA followed by Šídák’s multiple comparisons test. Fecal metagenomic data were analysed using exact Wilcoxon rank-sum tests, PERMANOVA and PERMDISP as described. Significance level was set at α = 0.05. Statistical analysis was performed using Prism (GraphPad Software).

## Supporting information

Raw data table. S1

## Acknowledgments

This research was supported in part by the Intramural Research Program of the National Institutes of Health (NIH). The contributions of the NIH author(s) were made as part of their official duties as NIH federal employees, are in compliance with agency policy requirements, and are considered Works of the United States Government. However, the findings and conclusions presented in this paper are those of the author(s) and do not necessarily reflect the views of the NIH or the U.S. Department of Health and Human Services. This work was supported by the NIAID Division of Intramural Research. We thank the NIAID animal facility staff for care of all animals involved in the study; We thank O. Schwartz, S. Ganesan, M. Smelkinson and the NIAID Biological Imaging facility for providing equipment and technical support in confocal microscopy; We thank the staff of the NIAID Gnotobiotic Animal Facility and the NIAID Microbiome Program for technical assistance. Schematic figures were drawn using Figdraw (figdraw.com). We thank Yasmine Belkaid (NIAID) for sharing IL-25 reporter mice. We thank Andrea Reboldi, Mihalis Lionakis, Niki Moutsopoulos, and Hao Jin for helpful discussions.

---

**Extended Data Fig 1.**
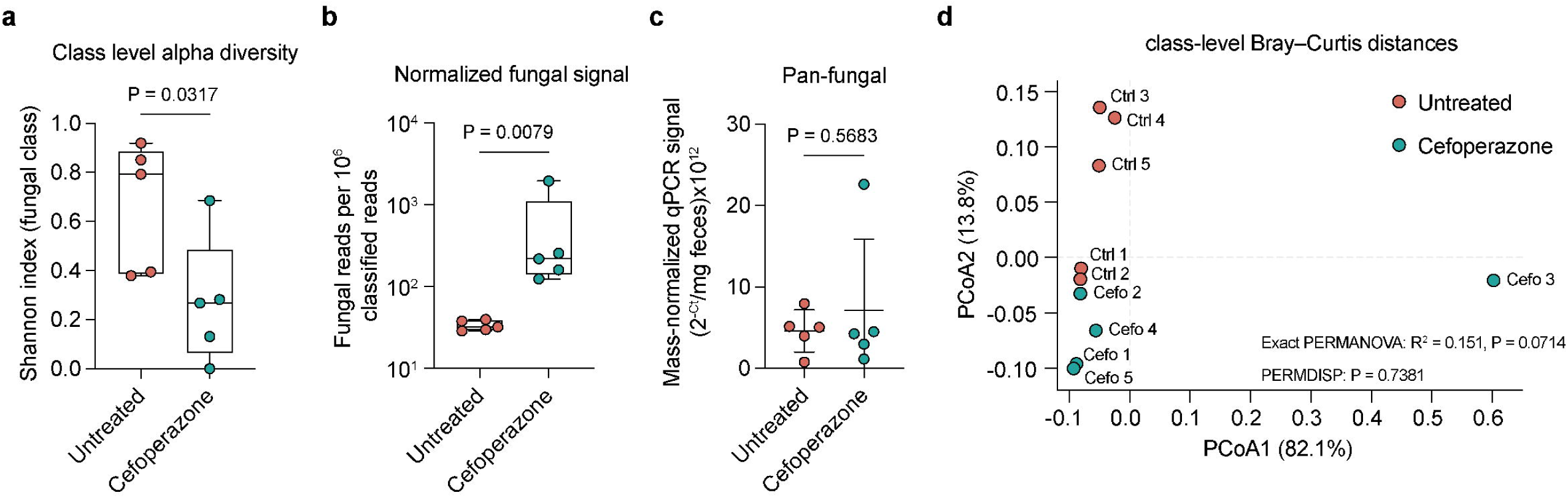
Effect of cefoperazone treatment on the fecal mycobiota. **a,** Fungal class-level alpha diversity quantified using the Shannon index. **b,** Fungal sequencing reads normalized per 10^6^ reads classified across Bacteria, Archaea, Eukaryota and Viruses. **c,** Pan-fungal qPCR signal normalized to the mass of fecal used for DNA extraction and shown as (2^−Ct^ per mg feces) × 10^12^. **d,** Principal-coordinate analysis of Bray–Curtis dissimilarities calculated from fungal class-level relative abundances. Community composition was assessed by exact PERMANOVA, and homogeneity of dispersion was assessed by PERMDISP. Each point represents one mouse; Box plots show median, quartiles and range (**a,b**); mean ± s.d. (**c**). Two-sided exact rank-sum permutation tests (**a,b**) or two-sided Welch’s t-test (**c**).

**Extended Data Fig 2.**
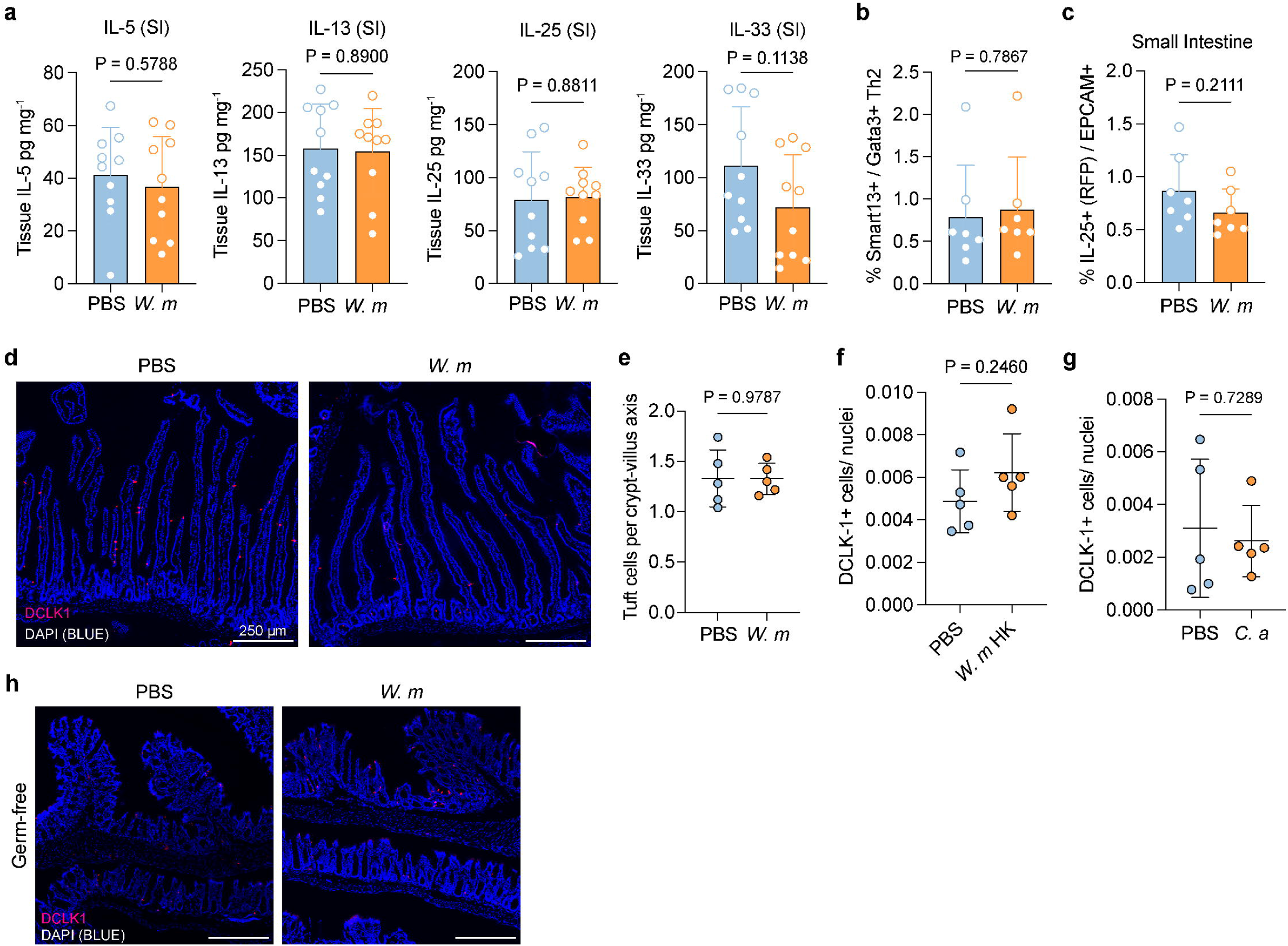
Regional and fungal specificity of *W. mellicola* induced tuft cell responses. **a,** ELISA of IL-5, IL-13, IL-25 and IL-33 protein in small intestinal tissue from SPF mice treated with PBS or colonized with *W. mellicola* (*W. m*) (*n=*10). **b,** Percentage of Smart13⁺ cells among Gata3⁺ Th2s in the proximal-mid colonic lamina propria from mice treated as indicated (*n=7*). **c,** Percentage of IL-25 reporter (RFP⁺) expression among EpCAM⁺ epithelial cells in duodenum and jejunum from indicated treatment groups (*n=7*). **d,e,** Representative images (**d**) and DCLK1^+^ tuft cells quantification (**e**) of small intestinal sections from SPF mice (*n=*5) treated as indicated. **f,** DCLK1+ tuft cells quantification of proximal-mid colon sections from SPF mice administered PBS or 1 × 10^7^ heat-killed *W. mellicola* (*n=*5, *W. mellicola* conidia were exposed at 95°C for 10 minutes). **g,** DCLK1+ tuft cells quantification of proximal-mid colon sections from SPF mice administered PBS or *C. albicans* (*n=*5). **h,** Representative images of colonic tissue sections from germ-free mice treated as indicated. Data are mean ± s.d. two-sided Welch’s t-test (**a,b,c,e,f,g**).

**Extended Data Fig 3.**
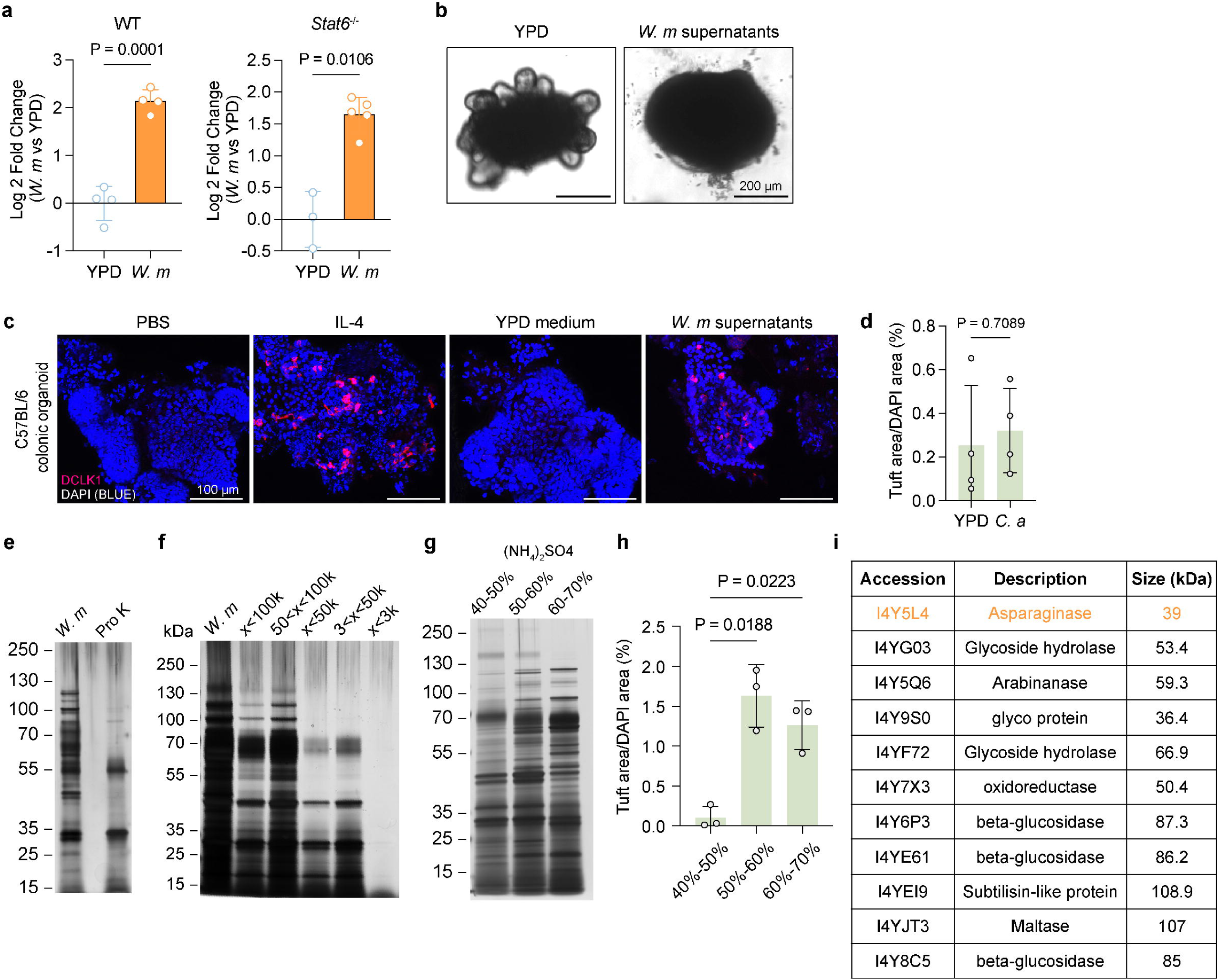
Biochemical characterization of the tuft cell-inducing activity in *W. mellicola* culture supernatant **a,** qPCR quantification of *Dclk1* expression in wild-type (WT) (n=4) and *Stat6*^−/-^ (n=3-5) intestinal organoids treated with YPD control medium or *W. mellicola* supernatant. Expression is shown as log 2-fold change relative to the control medium (*Dclk1* normalized to *Eef2*). **b,** Bright-field images of intestinal organoids after 3 days of *W. m* supernatants or control medium treatment. **c,** Representative images of C57BL/6 proximal colon derived organoids treated with PBS (vehicle control), IL-4, YPD medium, or *W. m* supernatants stained for the tuft cell marker DCLK1. **d,** Quantification of DCLK1⁺ tuft cell area in organoids treated with *C. albicans* culture supernatant (*n=*4). **e,** Silver-stained SDS-PAGE analysis of original *W. m* supernatant and Proteinase K-digested (Pro K) *W. m* supernatant. **f,** Silver-stained SDS-PAGE analysis of *W. m* supernatant fractionated by molecular-weight cut-offs filtration. **g,** Silver-stained SDS-PAGE analysis of *W. m* supernatant fractions from ammonium sulfate ((NH₄)₂SO₄) precipitation at 40-50%, 50-60%, and 60-70% saturation. **h,** Quantification of DCLK1⁺ tuft cell area in organoids treated with indicated (NH₄)₂SO₄ saturation (n=3). **i,** Table of proteins identified by mass spectrometry in the active fractions, including UniProt accession, description, and predicted molecular size (kDa). Data are mean ± s.d. two-sided Welch’s t-test (**a**) or Brown–Forsythe and Welch ANOVA with Dunnett’s T3 (**h**).

**Extended Data Fig 4.**
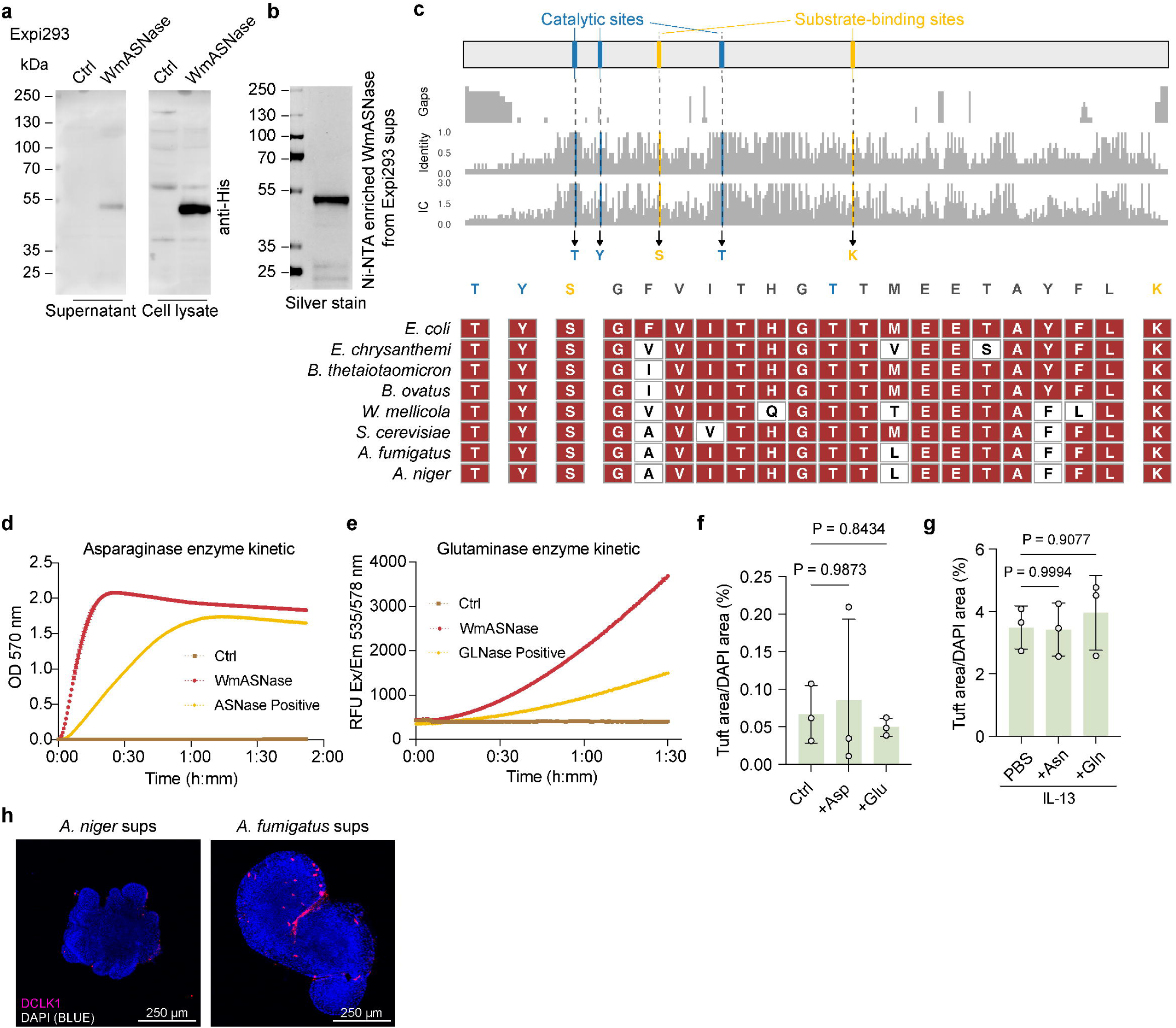
Recombinant *W. mellicola* L-asparaginase (WmASNase) is a dual-specificity enzyme sufficient to drive tuft cell expansion **a,** Western blot analysis of conditioned medium and cell lysate from Expi293 cells transfected with empty vector (Ctrl) or His-tagged WmASNase. **b,** Silver-stained analysis of WmASNase enriched from Expi293 conditioned medium by Ni-NTA affinity chromatography. **c,** Sequence characteristics and amino acid conservation along the L-asparaginase between indicated orthologs and the reference *E. coli* type II L-asparaginase. Conservation scores (identity, gaps, IC) are shown above the alignment, with highlighted catalytic sites (marked in blue) and substrate-binding sites (marked in yellow). **d,** Asparaginase enzyme kinetic assay measuring optical density at 570 nm (OD570) over time (h:mm) for Ctrl (brown), WmASNase (red), and ASNase positive control (yellow). **e,** Glutaminase enzyme kinetic assay measuring relative fluorescence units (RFU Ex/Em 535/578) over time (h:mm) for Ctrl (brown), WmASNase (red), and GLNase positive control (yellow). **f,** Quantification of DCLK1⁺ tuft cell area in organoids treated with aspartate (5 mM) or glutamate (5 mM) (n=3). **g,** Quantification of DCLK1⁺ tuft cell area in organoids treated with IL-13 supplemented with asparagine (5 mM) or glutamine (5 mM) (n=3). **h,** Representative images of wild-type small intestinal organoids treated with *A. niger* or *A. fumigatus* culture supernatants and stained for the tuft cell marker DCLK1. Data are mean ± s.d. Brown–Forsythe and Welch ANOVA with Dunnett’s T3 (**f,g**).

**Extended Data Fig 5.**
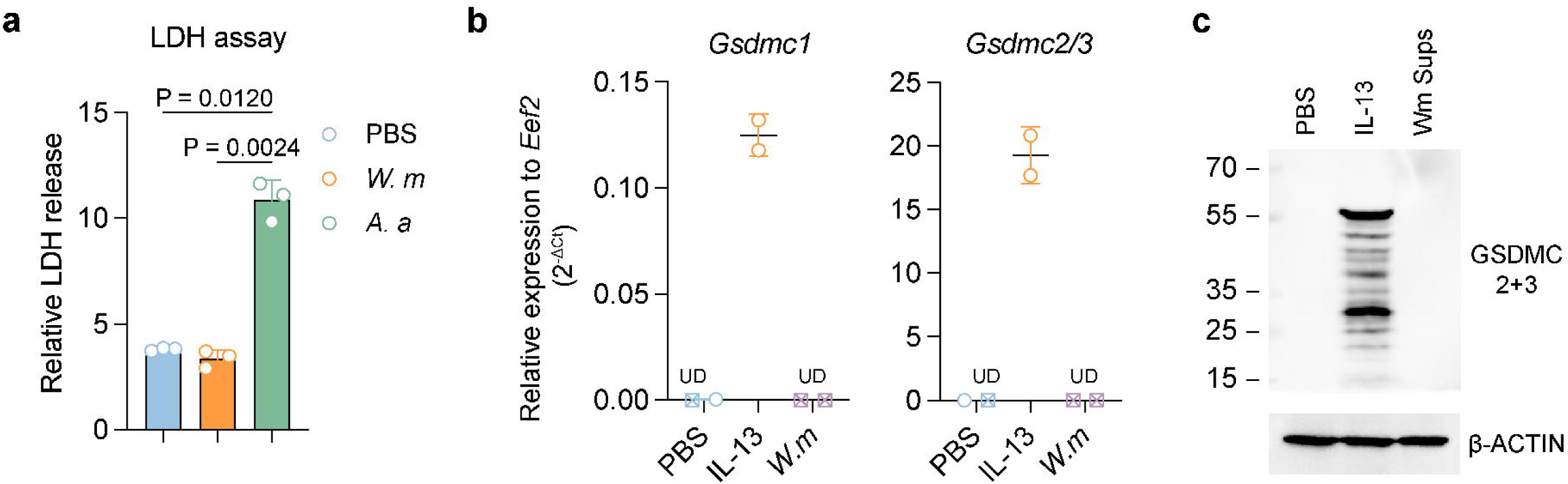
Assessment of acute LDH release and GSDMC expression following W. mellicola supernatant exposure. **a,** LDH release from NCI-H292 lung epithelial cells treated for 30 min with PBS, *W. mellicola* supernatant (PBS dialyzed) or *A. alternata* extract (n = 3). **b,** RT–qPCR quantification of *Gsdmc1* and *Gsdmc2/3* expression in organoids treated with PBS, IL-13 or *W. mellicola* supernatant (treated for 12 h). Expression was normalized to *Eef2* and shown as 2^−ΔCt^ (n = 2). Crossed circles represent samples with undetermined Ct value (UD). **c,** Western blot analysis of GSDMC2/3 protein in PBS, IL-13 and *W. mellicola* supernatant treated organoids (treated for 18 h). β-actin was used as a loading control. Data are mean ± s.d. Brown–Forsythe and Welch ANOVA with Dunnett’s T3 (**a**).

**Extended Data Fig 6.**
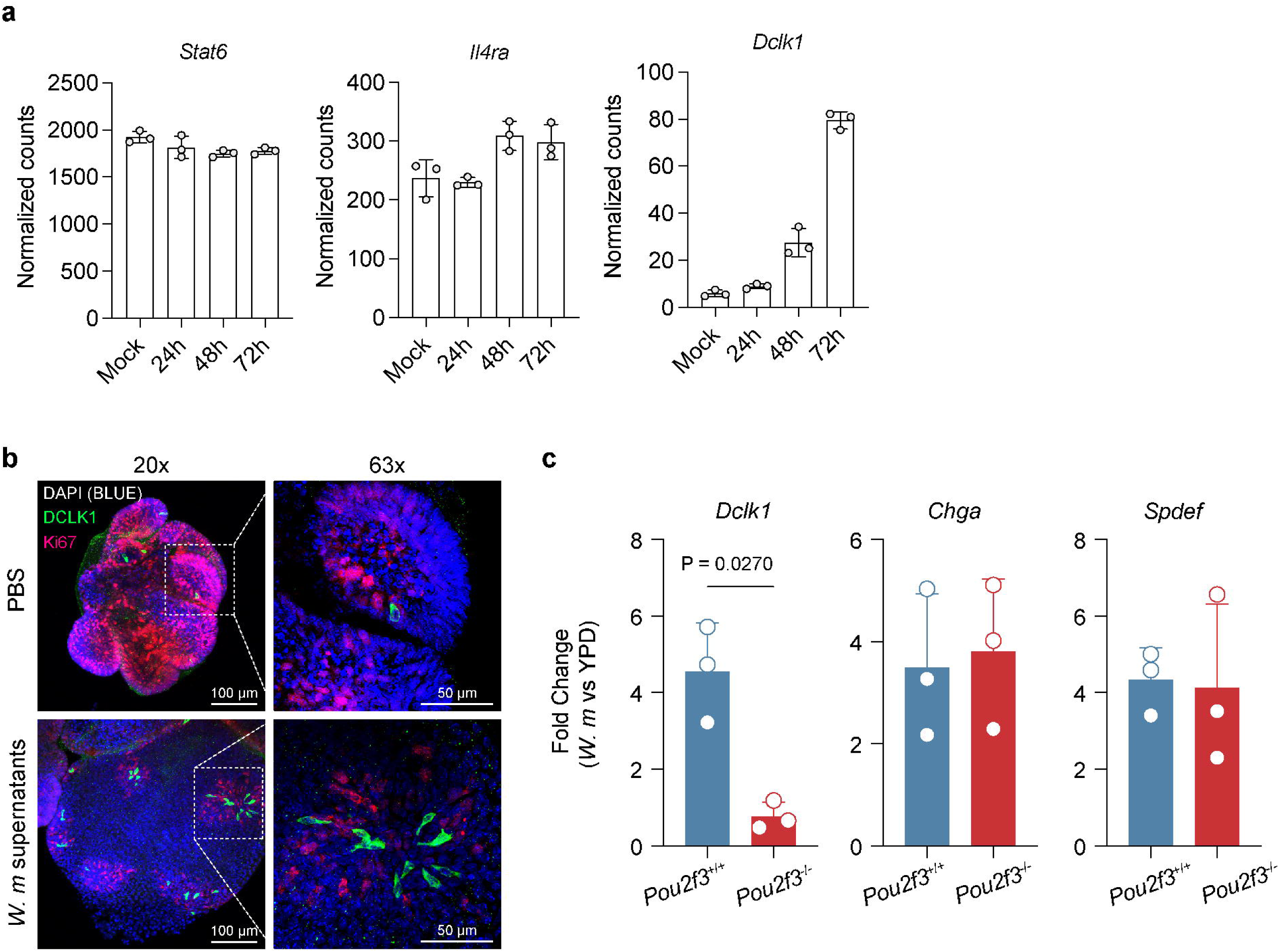
Amino acid depletion is associated with reduced epithelial proliferation and altered lineage associated gene expression. **a,** Expression levels (DESeq2 normalized counts) of the indicated genes across different time points from RNA-seq (n = 3). **b,** Representative images of intestinal organoids treated with PBS *or W. mellicola* supernatant and stained for DCLK1, Ki67 and DAPI. Scale bars, 100 µm (20×) and 50 µm (63×). **c,** qPCR analysis of the indicated lineage associated genes in *Pou2f3*^+/+^ and *Pou2f3*^−/-^ organoids (n=3) treated with YPD and *W. mellicola* culture supernatant (normalized with *Eef2*). Data are mean ± s.d. two-sided unpaired Welch’s t-tests (**c**).

**Extended Data Fig 7.**
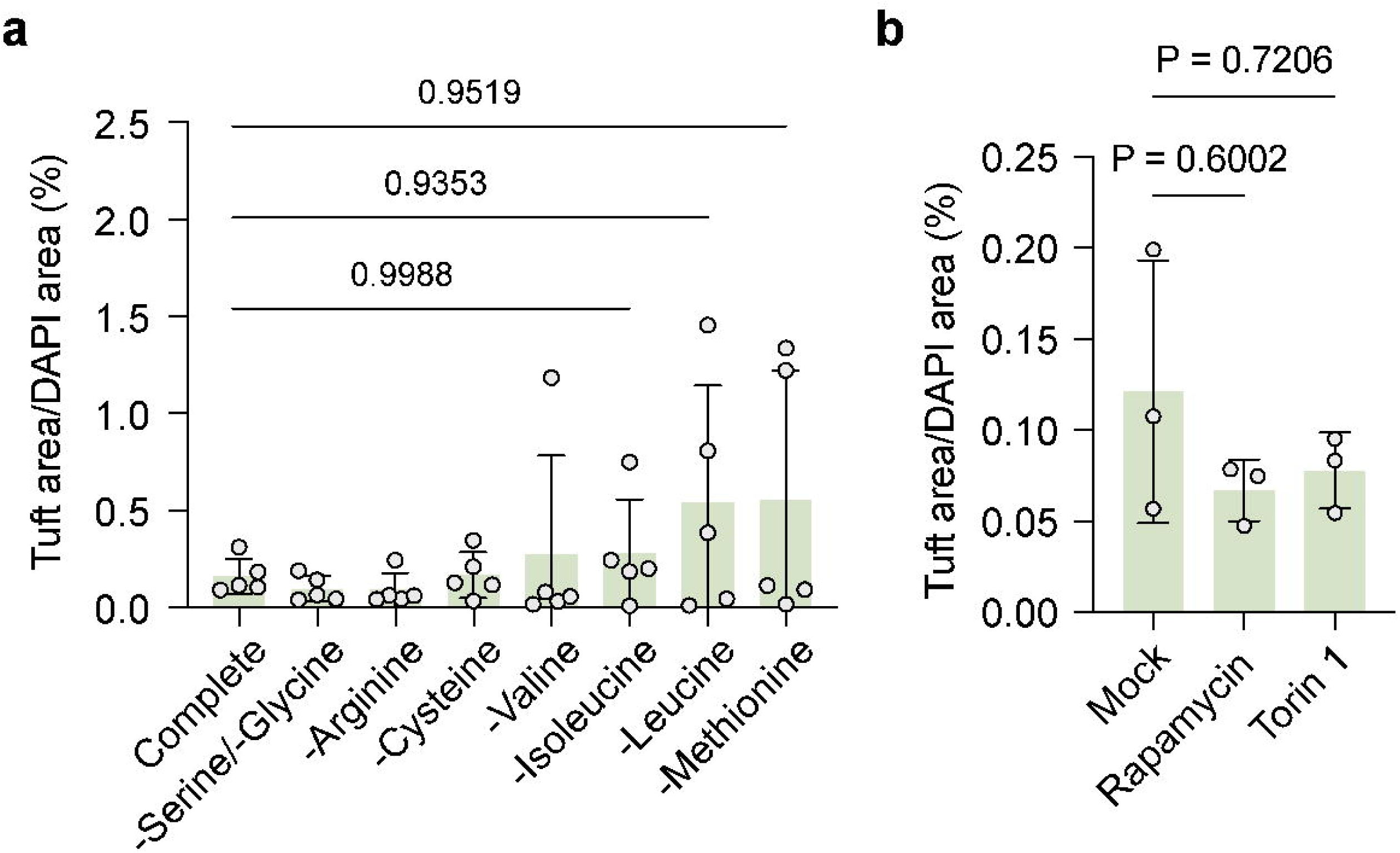
Selected amino acid withdrawal and mTOR inhibition are insufficient to induce tuft cell expansion. **a,** Quantification of DCLK1⁺ tuft cell area in organoids treated with amino acid defined complete medium or medium lacking serine and glycine (−Ser/−Gly), arginine (−Arg), cysteine (−Cys), valine (−Val), isoleucine (−Ile), leucine (−Leu) or methionine (−Met) (*n=*5). **b,** Quantification of DCLK1⁺ tuft cell area in organoids treated with vehicle control (Mock), rapamycin (50 nM) or Torin 1 (200 nM) (n=3). Data are mean ± s.d. Brown–Forsythe and Welch ANOVA with Dunnett’s T3 (**a,b**).

**Extended Data Fig 8.**
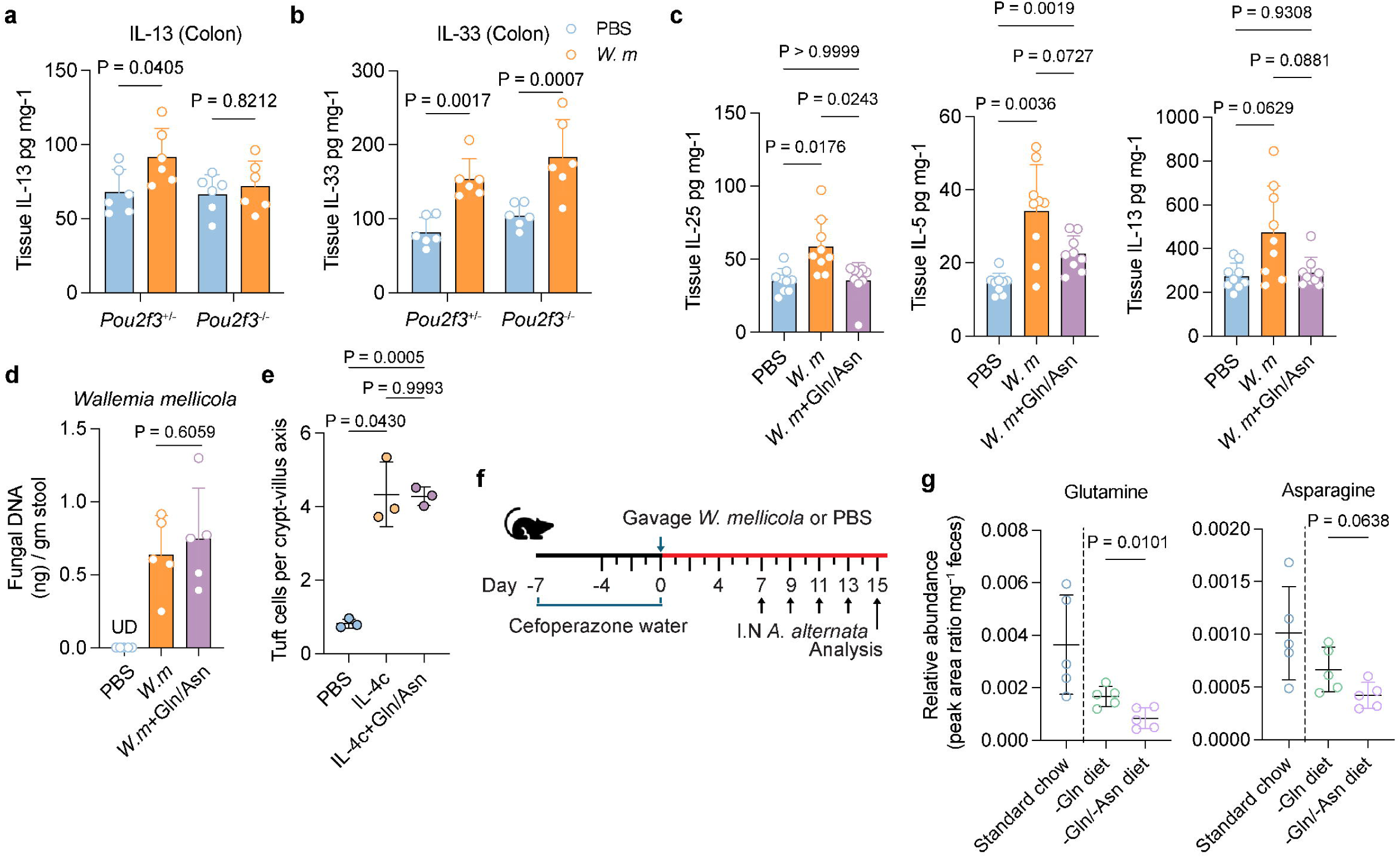
Tuft cell deficiency attenuates *W. mellicola*-induced colonic IL-25 production **a,b,** ELISA of IL-13 (**a**) and IL-33 (**b**) protein in proximal-mid colon in *Pou2f3*^+/-^ and tuft cell deficient (*Pou2f3*^−/-^) mice following colonization with *W. mellicola* (*n=*6). **c,** ELISA of IL-25, IL-5 and IL-13 in proximal-mid colon tissue from mice given PBS or following colonization with *W. mellicola* and provided control or combined glutamine/asparagine supplemented drinking water (75 mM) (*n=*9). **d,** qPCR quantification of fecal *W. mellicola* genomic DNA and normalized to fecal mass in indicated groups (n = 5). (UD, undetermined Ct values). **e,** DCLK1+ tuft cells quantification of small intestinal sections from mice treated with PBS or IL-4 complex (IL-4c) and provided control or combined glutamine/asparagine drinking water (*n=*3). **f,** Schematic of the *W. mellicola* colonization and intranasal *A. alternata* challenge to assess the subsequent airway response. **g,** Relative abundance of glutamine and asparagine in fecal samples in mice maintained on standard chow (shown for reference only), a -Gln diet or -Gln/-Asn diet, measured by LC-MS and shown as ratio of analyte to d3-leucine peak area per milligram of feces (*n = 5*). Data are mean ± s.d. two-way ANOVA with Šídák’s test (**a,b**), Brown–Forsythe and Welch ANOVA with Dunnett’s T3 (**c,d,e**) or two-sided Welch’s t-test (**g**).

## References

1 Donia, M. S. & Fischbach, M. A. HUMAN MICROBIOTA. Small molecules from the human microbiota. Science 349, 1254766 (2015). 10.1126/science.1254766

2 Eshleman, E. M. & Alenghat, T. Epithelial sensing of microbiota-derived signals. Genes Immun 22, 237–246 (2021). 10.1038/s41435-021-00124-w

3 Liu, W. W. et al. A gut sense for a microbial pattern regulates feeding. Nature 645, 729–736 (2025). 10.1038/s41586-025-09301-7

4 Vaishnava, S., Behrendt, C. L., Ismail, A. S., Eckmann, L. & Hooper, L. V. Paneth cells directly sense gut commensals and maintain homeostasis at the intestinal host-microbial interface. Proc Natl Acad Sci U S A 105, 20858–20863 (2008). 10.1073/pnas.0808723105

5 Hooper, L. V. Epithelial cell contributions to intestinal immunity. Adv Immunol 126, 129–172 (2015). 10.1016/bs.ai.2014.11.003

6 Chen, H. et al. Highly multiplexed bioactivity screening reveals human and microbiota metabolome-GPCRome interactions. Cell 186, 3095–3110 e3019 (2023). 10.1016/j.cell.2023.05.024

7 Chen, H. et al. A Forward Chemical Genetic Screen Reveals Gut Microbiota Metabolites That Modulate Host Physiology. Cell 177, 1217–1231 e1218 (2019). 10.1016/j.cell.2019.03.036

8 Nadjsombati, M. S. et al. Detection of Succinate by Intestinal Tuft Cells Triggers a Type 2 Innate Immune Circuit. Immunity 49, 33–41 e37 (2018). 10.1016/j.immuni.2018.06.016

9 Schneider, C. et al. A Metabolite-Triggered Tuft Cell-ILC2 Circuit Drives Small Intestinal Remodeling. Cell 174, 271–284 e214 (2018). 10.1016/j.cell.2018.05.014

10 Liao, Y. et al. Fungal symbiont transmitted by free-living mice promotes type 2 immunity. Nature 636, 697–704 (2024). 10.1038/s41586-024-08213-2

11 Chikina, A. S. et al. Macrophages Maintain Epithelium Integrity by Limiting Fungal Product Absorption. Cell 183, 411–428 e416 (2020). 10.1016/j.cell.2020.08.048

12 Mazmanian, S. K., Liu, C. H., Tzianabos, A. O. & Kasper, D. L. An immunomodulatory molecule of symbiotic bacteria directs maturation of the host immune system. Cell 122, 107–118 (2005). 10.1016/j.cell.2005.05.007

13 Vaishnava, S. et al. The antibacterial lectin RegIIIgamma promotes the spatial segregation of microbiota and host in the intestine. Science 334, 255–258 (2011). 10.1126/science.1209791

14 Price, A. E. et al. A Map of Toll-like Receptor Expression in the Intestinal Epithelium Reveals Distinct Spatial, Cell Type-Specific, and Temporal Patterns. Immunity 49, 560–575.e566 (2018). 10.1016/j.immuni.2018.07.016

15 Rauch, I. et al. NAIP-NLRC4 Inflammasomes Coordinate Intestinal Epithelial Cell Expulsion with Eicosanoid and IL-18 Release via Activation of Caspase-1 and -8. Immunity 46, 649–659 (2017). 10.1016/j.immuni.2017.03.016

16 Hausmann, A. et al. Intestinal epithelial NAIP/NLRC4 restricts systemic dissemination of the adapted pathogen Salmonella Typhimurium due to site-specific bacterial PAMP expression. Mucosal Immunol 13, 530–544 (2020). 10.1038/s41385-019-0247-0

17 Samperio Ventayol, P., et al. Bacterial detection by NAIP/NLRC4 elicits prompt contractions of intestinal epithelial cell layers. Proc Natl Acad Sci U S A 118 (2021). 10.1073/pnas.2013963118

18 Eshleman, E. M. et al. Microbiota-derived butyrate restricts tuft cell differentiation via histone deacetylase 3 to modulate intestinal type 2 immunity. Immunity 57, 319–332.e316 (2024). 10.1016/j.immuni.2024.01.002

19 Shi, K. et al. Epithelial cell membrane perforation induces allergic airway inflammation. Nature 645, 475–483 (2025). 10.1038/s41586-025-09331-1

20 Li, T. T. et al. Microbiota metabolism of intestinal amino acids impacts host nutrient homeostasis and physiology. Cell Host Microbe 32, 661–675.e610 (2024). 10.1016/j.chom.2024.04.004

21 Schneider, C., O’Leary, C. E. & Locksley, R. M. Regulation of immune responses by tuft cells. Nat Rev Immunol 19, 584–593 (2019). 10.1038/s41577-019-0176-x

22 Kotas, M. E., O’Leary, C. E. & Locksley, R. M. Tuft Cells: Context- and Tissue-Specific Programming for a Conserved Cell Lineage. Annu Rev Pathol 18, 311–335 (2023). 10.1146/annurev-pathol-042320-112212

23 von Moltke, J., Ji, M., Liang, H. E. & Locksley, R. M. Tuft-cell-derived IL-25 regulates an intestinal ILC2-epithelial response circuit. Nature 529, 221–225 (2016). 10.1038/nature16161

24 Howitt, M. R. et al. Tuft cells, taste-chemosensory cells, orchestrate parasite type 2 immunity in the gut. Science 351, 1329–1333 (2016). 10.1126/science.aaf1648

25 Gerbe, F. et al. Intestinal epithelial tuft cells initiate type 2 mucosal immunity to helminth parasites. Nature 529, 226–230 (2016). 10.1038/nature16527

26 Gerbe, F. et al. Distinct ATOH1 and Neurog3 requirements define tuft cells as a new secretory cell type in the intestinal epithelium. J Cell Biol 192, 767–780 (2011). 10.1083/jcb.201010127

27 Xiong, Z. et al. Intestinal Tuft-2 cells exert antimicrobial immunity via sensing bacterial metabolite N-undecanoylglycine. Immunity 55, 686–700.e687 (2022). 10.1016/j.immuni.2022.03.001

28 Zhao, M. et al. Epithelial STAT6 O-GlcNAcylation drives a concerted anti-helminth alarmin response dependent on tuft cell hyperplasia and Gasdermin C. Immunity 55, 623–638 e625 (2022). 10.1016/j.immuni.2022.03.009

29 Schubart, C. et al. Selective expression of constitutively activated STAT6 in intestinal epithelial cells promotes differentiation of secretory cells and protection against helminths. Mucosal Immunol 12, 413–424 (2019). 10.1038/s41385-018-0107-3

30. Billipp, T. E. et al. Tuft cell-derived acetylcholine promotes epithelial chloride secretion and intestinal helminth clearance. Immunity 57, 1243–1259 e1248 (2024). 10.1016/j.immuni.2024.03.023

31 McGinty, J. W. et al. Tuft-Cell-Derived Leukotrienes Drive Rapid Anti-helminth Immunity in the Small Intestine but Are Dispensable for Anti-protist Immunity. Immunity 52, 528–541 e527 (2020). 10.1016/j.immuni.2020.02.005

32 Kellogg, T. D. et al. Succinate-producing microbiota drives tuft cell hyperplasia to protect against Clostridioides difficile. J Exp Med 222 (2025). 10.1084/jem.20232055

33 Billipp, T. E., Nadjsombati, M. S. & von Moltke, J. Tuning tuft cells: new ligands and effector functions reveal tissue-specific function. Curr Opin Immunol 68, 98–106 (2021). 10.1016/j.coi.2020.09.006

34 McCotter, S. W., Horianopoulos, L. C. & Kronstad, J. W. Regulation of the fungal secretome. Curr Genet 62, 533–545 (2016). 10.1007/s00294-016-0578-2

35 Carrillo-Serradell, L. et al. The Human Mycobiome: Composition, Immune Interactions, and Impact on Disease. Int J Mol Sci 26 (2025). 10.3390/ijms26157281

36 Zhang, F., Aschenbrenner, D., Yoo, J. Y. & Zuo, T. The gut mycobiome in health, disease, and clinical applications in association with the gut bacterial microbiome assembly. Lancet Microbe 3, e969–e983 (2022). 10.1016/S2666-5247(22)00203-8

37 Wheeler, M. L. et al. Immunological Consequences of Intestinal Fungal Dysbiosis. Cell Host Microbe 19, 865–873 (2016). 10.1016/j.chom.2016.05.003

38 Skalski, J. H. et al. Expansion of commensal fungus Wallemia mellicola in the gastrointestinal mycobiota enhances the severity of allergic airway disease in mice. PLoS Pathog 14, e1007260 (2018). 10.1371/journal.ppat.1007260

39 Li, X. et al. Response to Fungal Dysbiosis by Gut-Resident CX3CR1(+) Mononuclear Phagocytes Aggravates Allergic Airway Disease. Cell Host Microbe 24, 847–856 e844 (2018). 10.1016/j.chom.2018.11.003

40 Boutin, R. C. T. et al. Bacterial-fungal interactions in the neonatal gut influence asthma outcomes later in life. Elife 10 (2021). 10.7554/eLife.67740

41 Kim, Y. G. et al. Gut dysbiosis promotes M2 macrophage polarization and allergic airway inflammation via fungi-induced PGE(2). Cell Host Microbe 15, 95–102 (2014). 10.1016/j.chom.2013.12.010

42 El-Gendi, H. et al. A Comprehensive Insight into Fungal Enzymes: Structure, Classification, and Their Role in Mankind’s Challenges. J Fungi (Basel) 8 (2021). 10.3390/jof8010023

43 Kanj, A. N. et al. The intestinal commensal fungus Wallemia mellicola enhances asthma in mice through Dectin-2. Med Mycol 62 (2024). 10.1093/mmy/myae004

44 Jancic, S. et al. A Taxonomic Revision of the Wallemia sebi Species Complex. PLoS One 10, e0125933 (2015). 10.1371/journal.pone.0125933

45 Liang, H. E. et al. Divergent expression patterns of IL-4 and IL-13 define unique functions in allergic immunity. Nat Immunol 13, 58–66 (2011). 10.1038/ni.2182

46 Neill, D. R. et al. Nuocytes represent a new innate effector leukocyte that mediates type-2 immunity. Nature 464, 1367–1370 (2010). 10.1038/nature08900

47 Klein Wolterink, R. G., et al. Pulmonary innate lymphoid cells are major producers of IL-5 and IL-13 in murine models of allergic asthma. Eur J Immunol 42, 1106–1116 (2012). 10.1002/eji.201142018

48 Salimi, M. et al. A role for IL-25 and IL-33-driven type-2 innate lymphoid cells in atopic dermatitis. J Exp Med 210, 2939–2950 (2013). 10.1084/jem.20130351

49 Van Dyken, S. J. et al. A tissue checkpoint regulates type 2 immunity. Nat Immunol 17, 1381–1387 (2016). 10.1038/ni.3582

50 Pastorelli, L., De Salvo, C., Vecchi, M. & Pizarro, T. T. The role of IL-33 in gut mucosal inflammation. Mediators Inflamm 2013, 608187 (2013). 10.1155/2013/608187

51 Kanj, A. N. et al. Dysbiosis of the intestinal fungal microbiota increases lung resident group 2 innate lymphoid cells and is associated with enhanced asthma severity in mice and humans. Respir Res 24, 144 (2023). 10.1186/s12931-023-02422-5

52 Wilen, C. B. et al. Tropism for tuft cells determines immune promotion of norovirus pathogenesis. Science 360, 204–208 (2018). 10.1126/science.aar3799

53 Lubkowski, J. et al. Mechanism of Catalysis by l-Asparaginase. Biochemistry 59, 1927–1945 (2020). 10.1021/acs.biochem.0c00116

54 Lubkowski, J. & Wlodawer, A. Structural and biochemical properties of L-asparaginase. FEBS J 288, 4183–4209 (2021). 10.1111/febs.16042

55 Idres, M. M. M. et al. α-Amylase, L-Asparaginase and Arginase Enzymes Production by Fungi Isolated from Rice Stored under Environmental Condition in Middle Egypt International Journal on Emerging Technologies 12, 48–58 (2021).

56 Zielezinski, A., Loch, J. I., Karlowski, W. M. & Jaskolski, M. Massive annotation of bacterial L-asparaginases reveals their puzzling distribution and frequent gene transfer events. Sci Rep 12, 15797 (2022). 10.1038/s41598-022-19689-1

57 Hassan, K. A., Attia, Y. M., Abou-Elazm, F. I., Abdella, A. & Kashef, M. T. Bioprocess optimization of L-asparaginase produced by CCM F-358: In vitro and in vivo characterization. Biocatal Agr Biotech 77 (2026). ARTN104269 10.1016/j.bcab.2026.104269

58 Wathieu, C. et al. Loss of Elp3 blocks intestinal tuft cell differentiation via an mTORC1-Atf4 axis. EMBO J 43, 3916–3947 (2024). 10.1038/s44318-024-00184-4

59 Basak, O. et al. Induced Quiescence of Lgr5+ Stem Cells in Intestinal Organoids Enables Differentiation of Hormone-Producing Enteroendocrine Cells. Cell Stem Cell 20, 177–190 e174 (2017). 10.1016/j.stem.2016.11.001

60 Chaves-Perez, A. et al. Metabolic adaptations direct cell fate during tissue regeneration. Nature 643, 468–477 (2025). 10.1038/s41586-025-09097-6

61 Huang, L. et al. Tuft cells act as regenerative stem cells in the human intestine. Nature 634, 929–935 (2024). 10.1038/s41586-024-07952-6

62 Yamashita, J., Ohmoto, M., Yamaguchi, T., Matsumoto, I. & Hirota, J. Skn-1a/Pou2f3 functions as a master regulator to generate Trpm5-expressing chemosensory cells in mice. PLoS One 12, e0189340 (2017). 10.1371/journal.pone.0189340

63 Barr, J. et al. Injury-induced pulmonary tuft cells are heterogenous, arise independent of key Type 2 cytokines, and are dispensable for dysplastic repair. Elife 11 (2022). 10.7554/eLife.78074

64 Rane, C. K. et al. Development of solitary chemosensory cells in the distal lung after severe influenza injury. Am J Physiol Lung Cell Mol Physiol 316, L1141–L1149 (2019). 10.1152/ajplung.00032.2019

65 McKinley, E. T. et al. Optimized multiplex immunofluorescence single-cell analysis reveals tuft cell heterogeneity. JCI Insight 2 (2017). 10.1172/jci.insight.93487

66 Olawuni, B. & Bode, B. P. Asparagine as a signal for glutamine sufficiency via asparagine synthetase: a fresh evidence-based framework in physiology and oncology. Am J Physiol Cell Physiol 327, C1335–C1346 (2024). 10.1152/ajpcell.00316.2024

67 Liao, C. et al. TSLP links intestinal nutrient sensing with amplification of the ILC2-tuft cell circuit. Nat Immunol 26, 2218–2226 (2025). 10.1038/s41590-025-02328-y

68 Knott, S. R. V. et al. Asparagine bioavailability governs metastasis in a model of breast cancer. Nature 554, 378–381 (2018). 10.1038/nature25465

69 Burgess, R. R. Protein precipitation techniques. Methods Enzymol 463, 331–342 (2009). 10.1016/S0076-6879(09)63020-2

70 Miyoshi, H. & Stappenbeck, T. S. In vitro expansion and genetic modification of gastrointestinal stem cells in spheroid culture. Nat Protoc 8, 2471–2482 (2013). 10.1038/nprot.2013.153

71 Bankhead, P. et al. QuPath: Open source software for digital pathology image analysis. Sci Rep 7, 16878 (2017). 10.1038/s41598-017-17204-5

72 Minot, S. S., Krumm, N. & Greenfield, N. B. One Codex: a sensitive and accurate data platform for genomic microbial identification. BioRxiv (2015). 10.1101/027607

